# *De novo* design of high-affinity miniproteins that inhibit α-synuclein fibril formation

**DOI:** 10.64898/2026.12.14.773951

**Authors:** Sharrol Bachas, Vincent Q. Tran, Sophia Werner, Kathryn M. Collins, Antonin Kunka, Puwanat Sangkhapreecha, Ido Calman, Alexis Lawton, Anjali Nelliat, Daniel Benjamin, Nils-Alexander Lakomek, Alexander K. Buell, Wolfgang Hoyer, Hamed Shaykhalishahi

**Affiliations:** Onava, Inc., San Francisco, CA, USA; Institut für Physikalische Biologie, Faculty of Mathematics and Natural Sciences, Heinrich Heine University Düsseldorf, Universitätsstraße 1, 40225 Düsseldorf, Germany; Structural Biochemistry (IBI-7), Forschungszentrum Jülich GmbH, Wilhelm-Johnen-Straße, 52425 Jülich, Germany; Department of Biotechnology and Biomedicine, Technical University of Denmark, Søltofts Plads, Building 227, 2800 Kgs. Lyngby, Denmark; Immuto Scientific, Cambridge, MA, USA

## Abstract

De novo protein design enables programmable molecular recognition, yet intrinsically disordered proteins (IDPs) remain challenging targets because they lack well-defined structural interfaces. α-synuclein (αSyn), a protein involved in synaptic vesicle regulation, undergoes pathological aggregation into amyloid fibrils associated with Parkinson’s disease and related synucleinopathies. Selective stabilization of local conformational states offers a potential strategy for modulating amyloid assembly. Here, we use β-strand augmentation as a design principle and the αSyn segment encompassing the AS69-bound β-hairpin core as a biologically informed template to generate miniproteins that inhibit fibril formation.

Combining generative protein design with rapid cell-free expression and biolayer interferometry (BLI), we identified BB-6, a single-domain miniprotein with a dissociation constant (*K_D_*) of 60.1 nM for full-length αSyn, from an initial panel of 24 designs. Flow-induced dispersion analysis (FIDA) independently supported recognition of full-length monomeric αSyn in solution, yielding an apparent *K*_D_ of 31 nM. Subsequent phage-display screening of 1,000 computationally designed miniproteins expanded the sequence and predicted scaffold diversity of the binder panel. Selected fragment crystallizable (Fc) fusions exhibited apparent single-digit nanomolar binding affinities. BB-6 and HS-31 retained nanomolar binding to the familial Parkinson’s disease-associated A53T and E46K variants.

Chemical protein footprinting and residue-resolved nuclear magnetic resonance (NMR) measurements supported recognition of the intended αSyn region, while circular dichroism (CD) revealed binding-associated gains in ordered secondary structure. BB-6 exhibited low nonspecific binding in a baculovirus-particle enzyme-linked immunosorbent assay (BVP ELISA) in both His-tagged and Fc-fused formats. HS-31 displayed an apparent melting temperature of 76 °C, and BB-6 remained incompletely unfolded at 90 °C. Both miniproteins inhibited spontaneous aggregation at substoichiometric concentrations, reduced elongation-dominated seeded growth by more than 90% at equimolar concentrations relative to αSyn monomer.

Together, these findings demonstrate that biologically informed conformational templates, generative protein design and experimental optimization enable the engineering of high-affinity, thermally robust miniproteins that modulate the assembly of IDPs, providing a framework for targeting pathological protein aggregation.

## Introduction

Recent advances in generative artificial intelligence (AI), protein structure prediction, and sequence–structure optimization have substantially expanded the capabilities of *de novo* protein design, enabling the generation of high-affinity binders against diverse therapeutic targets [1–4]. Despite these advances, computational binder design remains strongly influenced by the structural and physicochemical properties of the target epitope, with polar, conformationally heterogeneous, and intrinsically disordered protein regions presenting particularly challenging design problems [5–7]. Exploiting fundamental principles of molecular recognition may provide a means of extending generative protein design to these otherwise challenging targets.

One particularly attractive mechanism of molecular recognition is β-strand augmentation, in which complementary β-strands from two proteins form a continuous intermolecular β-sheet. This interaction establishes a geometrically constrained network of backbone-mediated hydrogen bonds, while specificity can be encoded through strand register, twist, curvature, and complementary side-chain interactions. Widely observed in natural protein–protein interactions, β-strand augmentation provides complementary backbone hydrogen-bonding groups that can help recognize polar surfaces challenging to target through side-chain interactions alone [5,8].

In our recent work, we generated *de novo* miniproteins targeting human immunoglobulin E (IgE) [9]. The designed miniproteins were predicted to engage the IgE Cε3 domain through β-strand augmentation, with alanine-scanning mutagenesis identifying residues critical for target recognition. Complementary work from the Baker laboratory demonstrated that explicitly conditioning RFdiffusion on intermolecular β-strand pairing improved design success against exposed edge strands of folded proteins, yielding highly selective binders with picomolar and nanomolar affinities. Crystallographic characterization of a designed binder in complex with KIT further demonstrated the structural accuracy of this approach [5]. These findings motivated us to explore whether β-strand augmentation could be extended beyond structurally defined protein surfaces to recognize local conformational states of intrinsically disordered proteins (IDPs).

Recent studies have demonstrated that diffusion-based generative models can design binders against IDPs and intrinsically disordered regions by targeting selected binding-compatible conformations [6,7]. An intriguing extension of this capability is the design of binders that not only recognize disordered proteins but also modulate their biological activity through conformational stabilization. α-synuclein (αSyn) represents a particularly compelling target for investigating this concept. A 140-residue IDP involved in synaptic vesicle regulation, αSyn undergoes pathological aggregation into amyloid fibrils associated with Parkinson’s disease and related synucleinopathies. Its involvement in disease pathogenesis is supported by mutations and locus multiplication of the *SNCA* gene in familial Parkinson’s disease and its identification as a major component of Lewy bodies [10–12]. Although monomeric αSyn samples a broad conformational ensemble, its assembly into amyloid fibrils involves the adoption of ordered cross-β structures, giving rise to distinct fibril polymorphs that differ in morphology, thermodynamic stability, seeding activity, and toxicity [13,14]. Selective recognition and stabilization of local conformational states may therefore provide a means of interfering with productive amyloid assembly.

Recent studies have exploited fibril-derived structural features to computationally design αSyn-binding proteins. In their July 2026 preprint, Zhang et al. targeted β-strands within the non-amyloid-β component (NAC) region and identified binders that inhibited αSyn fibril formation at substoichiometric concentrations [15]. In a complementary approach, Sadek et al. developed AmyBind to generate miniproteins targeting structural features of mature αSyn fibrils [16]. These studies establish the feasibility of computationally targeting distinct conformational states of αSyn and motivate alternative strategies for coupling high-affinity recognition of the full-length protein to functional inhibition.

We considered an alternative design strategy using experimentally characterized αSyn conformations linked to inhibition of amyloid assembly. The engineered β-wrapin AS69 provides a structural and functional precedent. The solution nuclear magnetic resonance (NMR) structure of the AS69–αSyn complex, Protein Data Bank (PDB) entry 4BXL, revealed that residues 37–54 adopt a β-hairpin conformation within the AS69 homodimer [17]. This β-hairpin lies N-terminal to the canonical NAC region (residues 61–95) and encompasses sites of familial Parkinson’s disease-associated substitutions, including E46K, H50Q, G51D and A53T [17]. Among these substitutions, A53T was the first SNCA mutation identified in families with autosomal dominant Parkinson’s disease [10], whereas E46K was subsequently associated with hereditary parkinsonism and Lewy body dementia [18]. Both substitutions have been reported to accelerate αSyn fibril formation under defined experimental conditions, with E46K additionally altering phospholipid binding [19]. Familial αSyn mutations can also differentially influence microscopic processes underlying amyloid formation [20]. The presence of these pathogenic substitutions within the AS69-stabilized β-hairpin provided a further rationale for designing binders capable of accommodating disease-associated sequence variation while retaining recognition of this aggregation-relevant region. Independent experiments identified P1 (residues 36–42) and P2 (residues 45–57), both overlapping this β-hairpin, as regulators of αSyn aggregation whose contributions depend on solution conditions [21]. Targeting P1 with the synthetic single-domain antibody αSP1 also inhibited αSyn amyloid formation at substoichiometric concentrations [22]. Complementary disulfide-engineering studies showed that stabilizing an intramolecular contact between the β1 and β2 sequence regions of αSyn can suppress aggregation [23]. Biochemical kinetic analyses subsequently demonstrated that AS69 inhibits fibril elongation through sequestration of monomeric αSyn and suppresses secondary nucleation at substoichiometric concentrations through the AS69–αSyn complex itself [24]. In elongation-dominated seeded assays, αSyn fibrils grow by monomer addition under neutral, quiescent conditions [28]. AS69 has also been shown to reduce aggregation-associated phenotypes in cellular and animal models [25,26].

Although AS69 recognizes monomeric αSyn with a reported affinity of approximately 240 nM [17], its disulfide-linked homodimeric architecture and the contribution of the Cys-28 intersubunit linkage to high-affinity binding present opportunities for further protein engineering. Single-polypeptide AS69 variants have been generated by optimizing the linkage between its two subunits [27]. However, whether generative design can transfer the functional conformational recognition principles of AS69 to unrelated, compact single-domain scaffolds remains an open question.

Building upon our previous work designing miniproteins predicted to engage IgE through β-strand augmentation [9], we hypothesized that the aggregation-associated β-hairpin stabilized by AS69 could serve as a biologically informed template for functional miniprotein design. We sought to generate proteins that recognize this local conformation through complementary backbone and side-chain interactions, without preserving the original AS69 sequence, fold or homodimeric architecture.

Here, we demonstrate the structure-guided *de novo* design of miniproteins targeting the aggregation-associated β-hairpin region of αSyn. Integrating generative design, rapid cell-free expression and phage-display selection yielded distinct predicted scaffolds with nanomolar binding to full-length αSyn. Biolayer interferometry confirmed target recognition, with independent solution-phase validation using the BB-6–esmGFP2 fusion in flow-induced dispersion analysis (FIDA). BB-6 and HS-31 also retained nanomolar binding to disease-associated E46K and A53T αSyn variants. Chemical protein footprinting and residue-resolved NMR provided complementary evidence of regional epitope engagement. Biophysical characterization revealed high thermal stability for BB-6 and HS-31 and low signals in polyreactivity testing for BB-6 in both tested formats. Both binders inhibited spontaneous aggregation and elongation-dominated seeded growth in a concentration-dependent manner. Together, these findings provide a proof of concept for using biologically informed conformational templates in *de novo* protein design to modulate IDP assembly.

## Results

### Rapid structure-guided de novo design of αSyn-binding miniproteins

Building upon our previous work exploiting β-strand augmentation for the *de novo* design of IgE-binding miniproteins [9], we investigated whether the same generative design strategy could be extended to IDPs. To establish a structurally defined target for computational design, the αSyn segment comprising residues 35–56, encompassing the AS69-bound β-hairpin core (residues 37–54), was extracted from the experimentally determined AS69–αSyn complex (PDB: 4BXL) and used as the structural input for Latent-X1, with the objective of generating compact miniproteins capable of recapitulating key features of AS69-mediated molecular recognition through intermolecular β-strand augmentation, without imposing constraints on the original AS69 sequence or scaffold (Fig. 1A). To accommodate disease-associated sequence variation within the targeted region, residues E46 and A53 were deliberately excluded from the designated interaction residues during computational design, with the aim of preserving recognition of the familial Parkinson’s disease-associated E46K and A53T variants.

**Figure 1.**
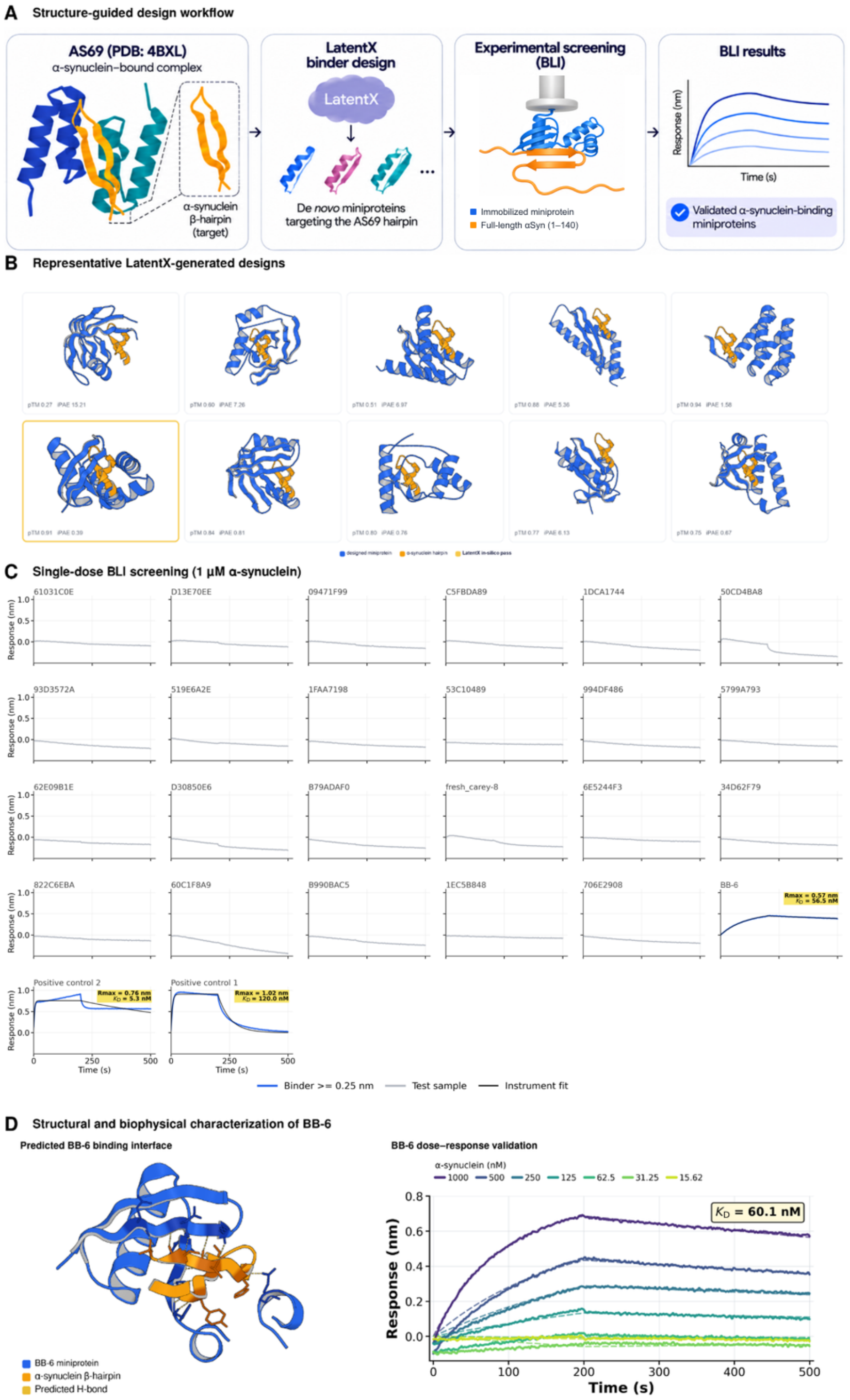
Structure-guided de novo design and experimental validation of α-synuclein-binding miniproteins. (A) Schematic of the structure-guided design workflow using the α-synuclein (αSyn) segment comprising residues 35–56, encompassing the AS69-bound β-hairpin core (residues 37–54), extracted from the AS69-bound complex (Protein Data Bank entry 4BXL) as a structural template for Latent-X–mediated miniprotein generation. An initial pool of 90 computationally generated miniproteins was narrowed to 24 candidates for rapid cell-free expression and biolayer interferometry (BLI) screening against full-length αSyn. (B) Representative Latent-X–generated complex structures illustrating the structural diversity of designed miniproteins and their predicted interactions with the αSyn target segment. Predicted template modeling (pTM) and interchain predicted aligned error (iPAE) scores are indicated for each design. Designed miniproteins and the αSyn target segment are shown in blue and orange, respectively, with yellow outlines indicating designs that passed in silico filtering. (C) Single-dose BLI screening of 24 designed miniproteins and two positive controls against 1 µM full-length human αSyn. Blue traces indicate binding responses exceeding the screening threshold of 0.25 nm, grey traces represent the remaining designs, and black traces indicate kinetic fits. The initial screening identified BB-6, with an estimated dissociation constant (*K*_D_) of 56.5 nM. (D) Predicted structure of the BB-6–αSyn target-segment complex highlighting intermolecular β-strand augmentation and predicted hydrogen-bonding interactions (yellow dashed lines). Dose–response BLI validation against seven twofold serial dilutions of full-length αSyn (15.62–1,000 nM) yielded a *K*_D_ of 60.1 nM for BB-6 in its single-domain format. Solid and dashed traces represent experimental measurements and kinetic fits, respectively; BLI experiments were conducted in duplicate.

An initial pool of 90 miniproteins was generated using Latent-X1, with representative complex models illustrating the structural diversity of the computational pool (Fig. 1B). Candidate binder–target complexes were computationally evaluated using the filtering and ranking strategy previously established in our IgE miniprotein design campaign, incorporating structural confidence and interface accuracy metrics recommended in the Latent-X technical report [4,9]. These included the interface predicted TM-score (ipTM > 0.8), minimum interchain predicted aligned error (min-iPAE < 1.0 Å), and complex root-mean-square deviation (RMSD < 2.0 Å) following independent refolding using Chai-1 [29]. Designs were further prioritized using a composite scoring function integrating binder predicted TM-score (pTM), min-iPAE, and complex RMSD, followed by visual inspection of the predicted interfaces to assess backbone hydrogen-bonding geometry, β-strand pairing, side-chain complementarity, and the absence of steric clashes. Following computational filtering, composite scoring and visual inspection of predicted interfaces, 24 designs were prioritized for experimental validation.

Selected designs were codon optimized and formatted for cell-free protein expression using Onava’s rapid protein design and experimental validation platform. Cell-free expressed miniproteins were directly captured onto biolayer interferometry (BLI) biosensors and challenged with 1 µM full-length human αSyn (residues 1–140). Although computational design was performed against the AS69-bound αSyn segment, experimental screening was conducted against full-length αSyn to establish whether the designed miniproteins could recognize the target within its native sequence context.

Of the 24 experimentally screened designs, one miniprotein, designated BB-6, exhibited a clear binding response exceeding the screening threshold of 0.25 nm, corresponding to an initial experimental hit rate of 4.2%. Single-dose kinetic analysis yielded an estimated dissociation constant (*K*_D_) of 56.5 nM, while the remaining designs exhibited no appreciable binding under the conditions tested (Fig. 1C).

To independently validate the affinity and binding kinetics of BB-6, we performed dose-dependent BLI measurements using seven twofold serial dilutions of full-length αSyn, ranging from 1 µM to 15.62 nM. BB-6 exhibited concentration-dependent binding, with kinetic analysis yielding a *K*_D_ of 60.1 nM, in close agreement with the affinity estimated from the initial single-dose screen (Fig. 1D).

The predicted BB-6–αSyn complex features a compact miniprotein scaffold that presents a β-strand complementary to the target segment, forming an extended intermolecular β-sheet supported by backbone hydrogen bonds and complementary side-chain interactions (Fig. 1D). Identification of BB-6 from a small experimentally screened design panel establishes the feasibility of generating high-affinity miniproteins against full-length αSyn using a localized, biologically informed conformational template.

### Phage-display expansion and recombinant validation of the αSyn binder panel

Having established the feasibility of target-segment-directed miniprotein design through rapid cell-free screening, we sought to expand the sequence and scaffold diversity of αSyn-binding miniproteins by integrating a 1,000-design Latent-X collection with high-throughput phage-display selection. Two rounds against 10 nM biotinylated full-length human αSyn were accompanied by matched no-antigen controls (Fig. 2A). HS-31, LB-95 and PD-52 each showed log₂ read-count enrichment scores greater than 6 relative to the control (Fig. 2B). The campaign also recovered BB-6, previously identified in the initial 24-design screen, without reads in the no-antigen pool. This recovery provided complementary experimental support for BB-6 while identifying additional candidates for recombinant validation.

**Figure 2.**
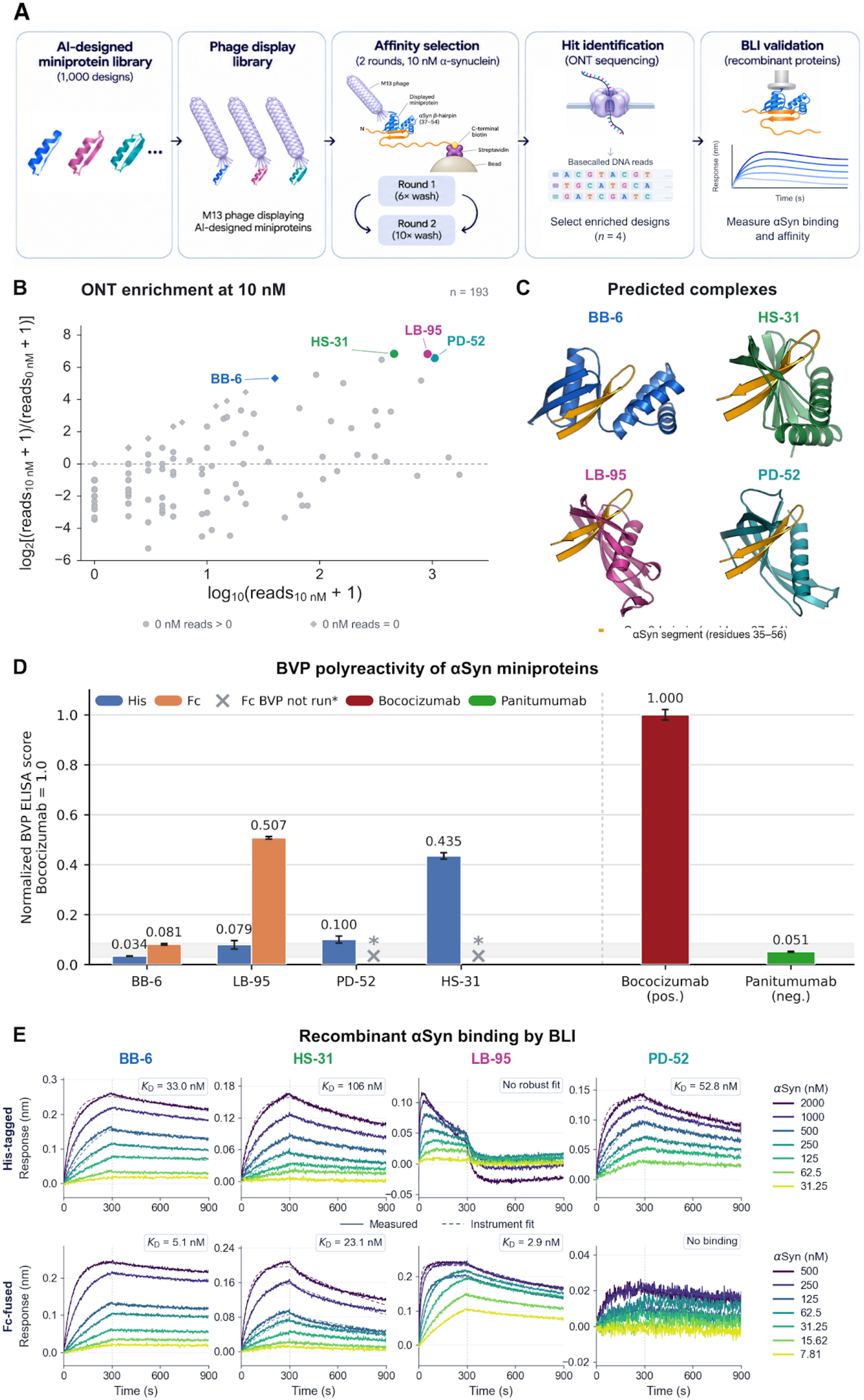
Phage-display recovery and recombinant validation of αSyn-binding miniproteins. (A) Workflow for screening an M13-displayed library of 1,000 AI-designed miniproteins through two rounds of affinity selection against 10 nM biotinylated full-length α-synuclein (αSyn), followed by Oxford Nanopore Technologies (ONT) sequencing, hit identification and recombinant biolayer interferometry (BLI) validation. (B) Read-count enrichment after the second 10 nM selection. Each point represents one of the 193 Latent-X designs in the final quality-controlled dataset. The x-axis shows log₁₀(reads10 nM + 1), and the y-axis shows log₂[(reads10 nM + 1)/(reads0 nM + 1)]. Grey markers indicate other displayed designs. Circles denote nonzero no-antigen reads and diamonds zero no-antigen reads. Colored markers identify the four designs followed up recombinantly, with colors matched to panel C. The dashed line denotes zero enrichment. See Methods for read-count processing and quality-control criteria, and Supplementary Table S2 for individual read counts of the four validated designs. (C) Latent-X predicted complexes for BB-6, HS-31, LB-95 and PD-52. The miniprotein is colored by phage hit and the αSyn target segment is shown in gold. (D) BVP ELISA polyreactivity scores for C-terminally His-tagged miniproteins and C-terminal Fc fusions on the vendor-normalized scale (Bococizumab positive control = 1.0). Panitumumab is the displayed negative control. Bars show assay summary scores from triplicate measurements (n = 3), and error bars show the corresponding normalized standard deviations. The displayed antibody controls derive from an Fc-format assay. Crosses and asterisks mark Fc-fused PD-52 and HS-31, which were not tested because low Chinese hamster ovary (CHO) expression yielded no qualified material. (E) Recombinant BLI validation of the four selected designs as C-terminally His-tagged binders captured on HIS-XT sensors or as C-terminal Fc fusions captured on Protein A sensors, each challenged with soluble full-length wild-type (WT) αSyn. His-tagged PD-52 was measured at six concentrations (2,000–62.5 nM). Solid traces show measurements and dashed traces show instrument-derived kinetic fits. BLI experiments were conducted in duplicate; representative kinetic fits and dissociation constants (*K_D_*) are shown; Fc-capture values are apparent in this assay configuration.

The four designs were predicted to engage the same αSyn target segment through distinct compact scaffold architectures (Fig. 2C; Supplementary Tables S1 and S2). Structural models of the four experimentally identified miniproteins reveal a shared predicted mode of molecular recognition through β-strand augmentation (Supplementary Fig. S1). Each model displays backbone contacts to both strands of the β-hairpin core, with six to ten intermolecular backbone N–O atom pairs within 3.5 Å (Supplementary Table S3). Backbone contacts involving αSyn residues Y39, G41 and V52 recur in all four complexes, while individual designs engage additional residues and display distinct predicted side-chain interactions. This convergence across diverse sequences and scaffold architectures supports β-strand augmentation as a design principle for targeting conformationally heterogeneous proteins.

Recombinant C-terminally His-tagged BB-6, HS-31 and PD-52 bound soluble full-length wild-type αSyn with KD estimates of 33.0, 106 and 52.8 nM, respectively; C-terminally His-tagged LB-95 did not support a robust kinetic fit. BB-6, HS-31 and LB-95 also bound as C-terminal Fc fusions, with apparent KD values of 5.1, 23.1 and 2.9 nM, respectively, whereas PD-52-Fc showed negligible response under these conditions (Fig. 2E). Protein-quality analyses showed predominant miniprotein bands and a predominant SEC-HPLC peak for BB-6-Fc, with greater heterogeneity for LB-95-Fc (Supplementary Fig. S2).

To identify miniproteins combining target recognition with low nonspecific binding, we incorporated baculovirus-particle enzyme-linked immunosorbent assay (BVP ELISA) into the experimental characterization workflow (Fig. 2D). BB-6 exhibited low normalized scores in both His-tagged and Fc-fused formats (0.034 and 0.081, respectively), comparable in magnitude to the panitumumab negative-control signal (0.051) on the vendor-normalized scale. The higher scores observed for His-tagged HS-31 (0.435) and Fc-fused LB-95 (0.507) highlight the importance of assessing nonspecific binding across distinct scaffolds and molecular formats. HS-31-Fc and PD-52-Fc were not evaluated by BVP ELISA because qualified material was unavailable.

Reciprocal BLI corroborated wild-type αSyn recognition by BB-6, HS-31 and PD-52, and Fc-capture experiments supported A53T recognition most clearly for BB-6 and LB-95 (Supplementary Fig. S3). Separate cell-free follow-up detected binding to both wild-type and A53T αSyn for all four designs (Supplementary Fig. S4). BB-6 and HS-31 were selected for further structural, biophysical and functional characterization based on the overall quality and consistency of their BLI profiles across the assay orientations, antigen variants and molecular formats evaluated. The combined computational and experimental strategy thus expanded the αSyn-binding repertoire across distinct predicted scaffold architectures, providing recombinant nanomolar binders for subsequent solution-phase, structural and biophysical characterization.

To test this design rationale in the recombinant C-terminally His-tagged format, we measured binding of BB-6 and HS-31 to full-length αSyn variants carrying the familial Parkinson’s disease-associated A53T or E46K substitutions. Both miniproteins retained concentration-dependent nanomolar binding to the two variants in duplicate BLI titrations. BB-6 bound A53T and E46K αSyn with dissociation constants of 66.7 and 12.6 nM, respectively, while HS-31 bound the same variants with dissociation constants of 329.2 and 39.5 nM (Supplementary Fig. S5; Supplementary Table S2).

### Solution-phase characterization of BB-6 binding to full-length αSyn

Although BLI established concentration-dependent binding of BB-6 to soluble full-length αSyn, surface-based binding measurements do not directly resolve the size or oligomeric state of the bound species in solution. To further characterize this interaction, we genetically fused BB-6 to esmGFP2, a *de novo* designed green fluorescent protein with enhanced brightness and thermal stability, generating a fluorescent reporter for flow-induced dispersion analysis (FIDA). By measuring changes in translational diffusion, FIDA enables the determination of the apparent hydrodynamic radius (*R*_h_) of the fluorescent reporter upon complex formation with unlabeled αSyn under solution-phase conditions (Fig. 3A) [30].

**Figure 3.**
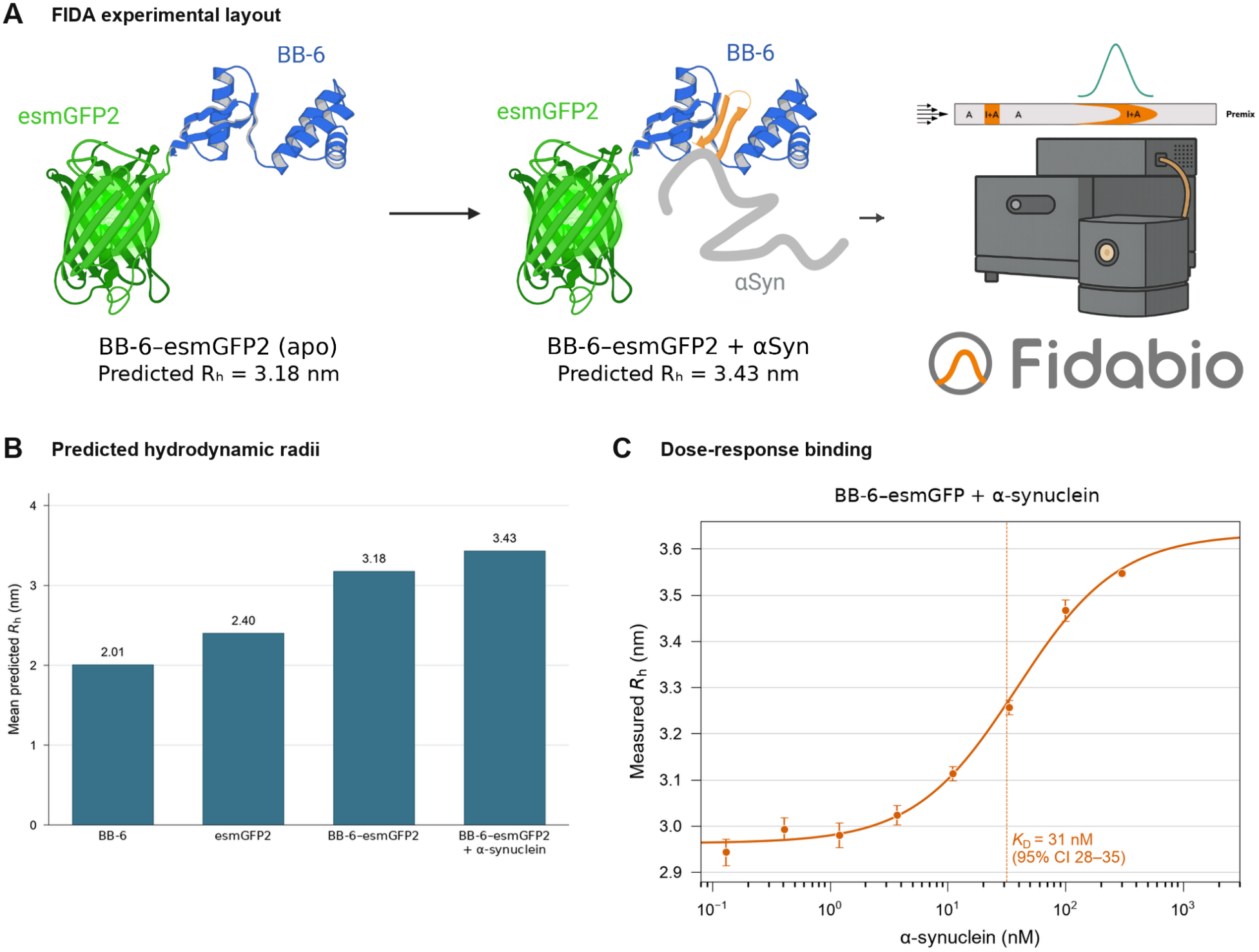
FIDA measurement of BB-6 binding to soluble full-length α-synuclein (αSyn). (A) Experimental design for a genetically encoded BB-6–esmGFP2 fluorescent reporter. BB-6 was fused to esmGFP2 through a flexible linker; addition of unlabeled αSyn increases the reporter hydrodynamic radius (R_h_) when αSyn binds BB-6, and FIDA measures this size change from the dispersion of the fluorescent species in solution. Representative structural models of the free and αSyn-bound reporter are shown with their predicted hydrodynamic radii. (B) Mean hydrodynamic radii predicted from ESMFold2, Boltz-2, and OpenDDE-v1 structural models of BB-6, esmGFP2, the fused BB-6–esmGFP2 reporter, and the BB-6–esmGFP2–αSyn complex. (C) FIDA titration of BB-6–esmGFP2 with unlabeled full-length αSyn. Points show fitted R_h_ values for the fluorescent reporter population at each αSyn concentration; the orange curve shows a 1:1 binding fit and the dashed line marks the fitted dissociation constant (*K_D_*). The fit yielded an apparent *K_D_* of 31 nM, with a 95% bootstrap confidence interval (CI) of 28–35 nM.

To establish the expected hydrodynamic dimensions of a monomeric complex, we calculated hydrodynamic radii from structural models generated using ESMFold2, Boltz-2 and OpenDDE-v1 [31–33]. Across the three modeling approaches, the mean predicted *R*_h_ increased from 3.18 nm for the unbound BB-6–esmGFP2 fusion to 3.43 nm upon complex formation with full-length αSyn (Fig. 3B).

Titration of full-length αSyn against BB-6–esmGFP2 resulted in a concentration-dependent increase in the hydrodynamic radius of the fluorescent reporter. The binding isotherm was well described by a 1:1 interaction model, yielding an apparent *K*_D_ of 31 nM (95% bootstrap confidence interval, 28–35 nM; 24 technical measurements), consistent with the nanomolar binding affinities independently determined by BLI (Fig. 3C). The fitted hydrodynamic radii of the unbound reporter and saturated complex were 2.96 nm and 3.63 nm, respectively, broadly consistent with the dimensions predicted from structural modeling.

Together, the nanomolar solution-phase binding response and measured hydrodynamic dimensions are consistent with recognition of monomeric, full-length αSyn by BB-6. These findings provide orthogonal validation of the BLI measurements and support high-affinity recognition independently of surface immobilization.

### Experimental epitope mapping by chemical protein footprinting

Although BLI established binding of the designed miniproteins to full-length αSyn and FIDA independently supported BB-6 binding in solution, these experiments did not localize the recognized region. Given the conformational heterogeneity of αSyn, regional epitope mapping was particularly important for evaluating our structure-guided design strategy. We therefore employed Immuto Scientific’s chemical protein footprinting and mass spectrometry platform [34–36] to examine whether BB-6 engagement was associated with protection near the AS69-stabilized β-hairpin within full-length αSyn.

BB-6 was evaluated in both His-tagged and Fc-fused formats to determine whether epitope recognition was conserved following Fc reformatting. Binding-induced changes in the chemical accessibility of αSyn were quantified at both the peptide and residue levels. Covalent labeling coupled to mass spectrometry reports differential side-chain reactivity, including changes associated with protein binding and conformation; radical trifluoromethylation is one established labeling chemistry [37,38]. Reductions in chemical modification relative to unbound αSyn were interpreted as evidence of residue protection upon complex formation, providing an experimental means of localizing the region of molecular recognition.

Residue-level footprinting of BB-6 showed protection concentrated predominantly within residues 34–60 of αSyn, encompassing the AS69-derived target segment (residues 35–56) and its β-hairpin core (residues 37–54) (Fig. 4A, B). Both His-tagged and Fc-fused BB-6 placed the strongest protection near this region, consistent with retention of regional recognition following Fc reformatting.

**Figure 4.**
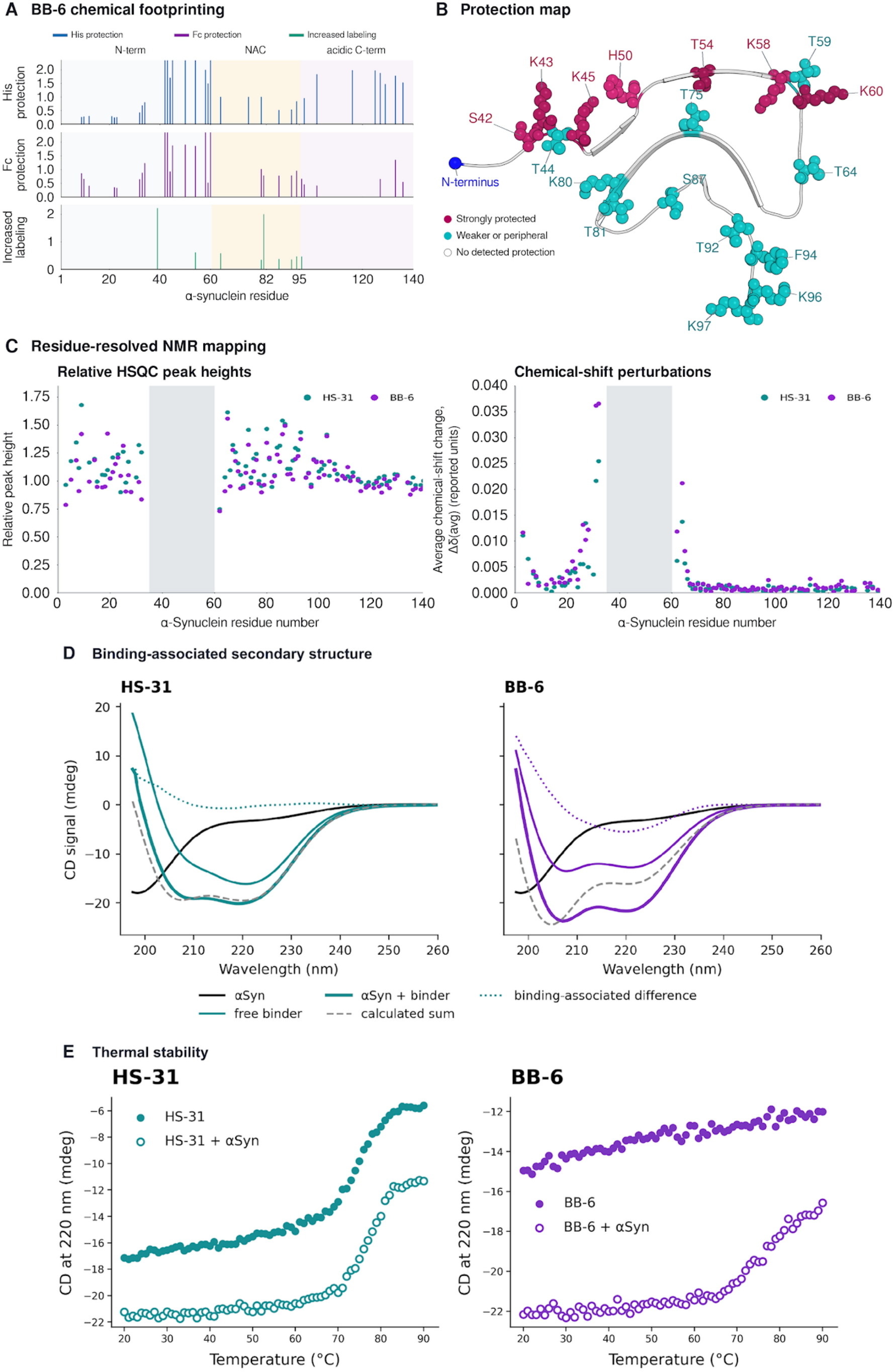
Orthogonal epitope mapping and biophysical characterization of αSyn-binding miniproteins. (A) Immuto chemical-footprinting profiles of full-length α-synuclein (αSyn) measured with His-tagged BB-6 and BB-6-Fc. Blue and purple denote His-tagged and Fc-fused BB-6, respectively, and green denotes increased labeling. (B) Structural mapping of αSyn protection upon BB-6 binding onto a single protomer from the 2.8 Å cryo-EM structure of N-terminally acetylated, full-length human αSyn fibrils (PDB: 6OSJ). Magenta denotes strong protection, teal weaker or peripheral protection, and grey no detected protection; the blue sphere marks the N-terminal end of the resolved segment. Protection clusters near the targeted β-hairpin region; the fibril protomer serves as a structural reference. (C) Relative HSQC peak heights (left) and weighted chemical-shift perturbations (right) for αSyn in the presence of HS-31 or BB-6 at 10 °C. The grey region marks residues 35–60, the principal region in which original free-state resonances became lost or unassignable upon binder addition. Missing positions were not assigned zero perturbation values. (D) Far-ultraviolet CD spectra for HS-31 (left) and BB-6 (right). Spectra are shown for αSyn alone, free binder, the equimolar αSyn–binder mixture, the calculated sum of the free components, and the difference between the measured mixture and calculated sum. Each protein was measured at 10 µM in 20 mM sodium phosphate, 50 mM NaCl, pH 7.2, at 20 °C. (E) CD thermal-melting profiles of free HS-31 and its αSyn mixture (left), and free BB-6 and its αSyn mixture (right). Two-state fits for HS-31 yielded apparent transitions at 76 °C and 79 °C, respectively; fitted curves are not displayed. Free BB-6 does not complete an unfolding transition below 90 °C. Measurements were recorded at 220 nm with 10 µM protein in the buffer used in D, using a 1 °C min⁻¹ heating rate.

In addition to protection, increased chemical labeling was observed at selected positions upon BB-6 binding (Fig. 4A). Most notably, the doubly trifluoromethylated Y39 species increased approximately 3.0-fold and 2.6-fold in the His-tagged and Fc-fused formats, respectively. Y39 lies within the targeted β-hairpin, suggesting that local conformational ordering may alter side-chain accessibility or reactivity even as neighboring residues become protected. Additional increases in labeling were observed within the NAC region at T81 in the His-tagged format and T64 and K80 in the Fc-fused format. Changes in chemical labeling were also detected in the C-terminal region. Previous covalent-labeling studies of αSyn proteoforms and NMR studies of transient long-range intramolecular interactions support the sensitivity of its conformational ensemble to perturbation [39,40]. These observations are consistent with binding-associated redistribution of residue accessibility and may reflect reorganization of transient intramolecular interactions rather than direct contacts at distal sites.

Collectively, the BB-6 protection profiles provide orthogonal evidence consistent with engagement of the intended AS69-recognized region within full-length αSyn.

### Regional epitope mapping and binding-associated structural changes

To independently validate the regional epitope recognition identified by chemical protein footprinting, we recorded ¹H–¹⁵N heteronuclear single quantum coherence (HSQC) NMR spectra of uniformly ¹⁵N-labeled αSyn in the absence and presence of the unlabeled miniproteins, following an approach previously used to characterize the interaction of αSyn with AS69 [17]. At 10 °C, resonances from nearly all residues in free αSyn were visible. Upon addition of either HS-31 or BB-6, certain αSyn resonances disappeared, whereas the majority of resonances were unaffected or showed only minor changes in intensity or chemical shift (Fig. 4C).

The disappearing resonances occurred predominantly within αSyn residues 35–60, in close agreement with both the computationally targeted segment, comprising αSyn residues 35–56 and encompassing the AS69-bound β-hairpin core (residues 37–54), and the predominant chemical-footprinting protection within residues 34–60. Thus, residue-resolved NMR provided independent experimental support that both miniproteins recognize the intended region within full-length αSyn. Complete spectral overlays are shown in Supplementary Fig. S6.

Circular dichroism (CD) spectroscopy was then used as a complementary approach to characterize the secondary structure of free HS-31 and BB-6 and the structural changes associated with binding to αSyn (Fig. 4D, Supplementary Note 1). The CD spectra of the free miniproteins were consistent with ordered secondary structure: BB-6 exhibited minima at 208 and 222 nm, whereas HS-31 displayed a minimum at 222 nm and a shoulder at 208 nm. Free αSyn showed a minimum at 199 nm, consistent with its intrinsically disordered nature.

To identify structural changes upon complex formation, the measured spectra of equimolar αSyn–miniprotein mixtures were compared with the calculated sums of the corresponding individual component spectra. For both HS-31 and BB-6, the difference spectrum changed from a positive signal near 200 nm to a negative signal in the 210–225 nm range, consistent with a gain of ordered secondary structure upon binding full-length αSyn and potentially including β-sheet structure.

Collectively, the close agreement between chemical protein footprinting and residue-resolved NMR, together with the binding-associated secondary structural changes observed by CD spectroscopy, provides strong complementary experimental support for recognition of the intended αSyn region and the underlying structure-guided design rationale.

### Designed αSyn-binding miniproteins exhibit high thermal stability

Before thermal characterization, dynamic light scattering (DLS) was used as a protein-quality assessment for purified BB-6 and HS-31. Autocorrelation and size-distribution profiles indicated homogeneous, monodisperse protein solutions for both miniproteins (Supplementary Fig. S7). Thermal unfolding profiles subsequently revealed substantial thermal stability for both designed miniproteins (Fig. 4E). HS-31 exhibited an apparent melting temperature of 76 °C in isolation and 79 °C in the presence of αSyn. BB-6 did not exhibit a complete unfolding transition within the experimentally accessible temperature range of up to 90 °C, consistent with high intrinsic thermal stability. The BB-6–αSyn mixture exhibited a broader thermal transition beginning at approximately 65 °C.

### BB-6 and HS-31 inhibit αSyn aggregation

To investigate whether recognition of the targeted αSyn region translates into functional inhibition of amyloid assembly, we evaluated BB-6 and HS-31 in spontaneous and seeded aggregation assays using thioflavin T (ThT) fluorescence. In the absence of miniproteins, 50 µM αSyn aggregated after a short lag phase and reached a steady state after approximately 40 h (Fig. 5A,B). Both miniproteins suppressed ThT-positive assembly in a concentration-dependent manner. At a binder:αSyn molar ratio of 1:10, the lag phase was prolonged relative to αSyn alone, whereas at ratios of 1:2 and 1:1, no substantial increase in ThT fluorescence was detected throughout the 140-h experiment. The inhibition observed at substoichiometric binder concentrations is reminiscent of the aggregation-inhibition profile reported for AS69 [17,24,26] and is consistent with interference in αSyn nucleation.

**Figure 5.**
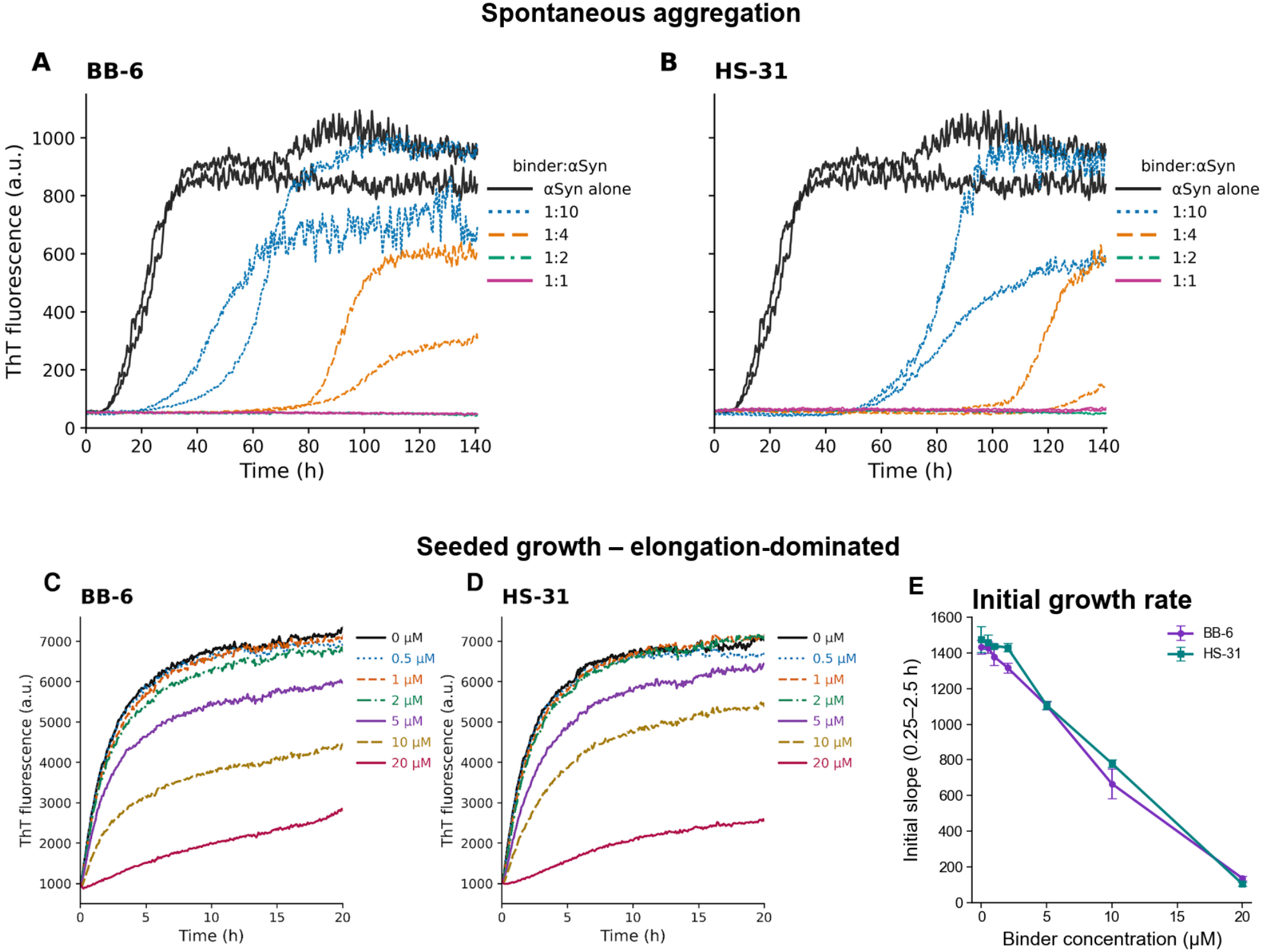
Inhibition of spontaneous α-synuclein aggregation and elongation-dominated seeded growth by BB-6 and HS-31. (A, B) Duplicate thioflavin T (ThT) fluorescence measurements of spontaneous aggregation of 50 µM α-synuclein (αSyn) alone or with BB-6 (A) or HS-31 (B) at binder:αSyn molar ratios of 1:10, 1:4, 1:2 and 1:1. Individual duplicate traces are shown. Reactions were monitored at 37 °C in 20 mM sodium phosphate, 50 mM NaCl, 0.05% NaN₃ and 20 µM ThT, pH 7.2. (C, D) ThT fluorescence kinetics of elongation-dominated seeded growth reactions containing 20 µM αSyn monomer, 2 µM F65 fibril seeds in monomer equivalents, and BB-6 (C) or HS-31 (D) at 0, 0.5, 1, 2, 5, 10 and 20 µM. Traces show means of three technical replicates; 0 µM binder is the uninhibited seeded-growth control. (E) Initial ThT fluorescence slopes over 0.25–2.5 h plotted against binder concentration on a linear x-axis (mean ± SD, three technical replicates). Seeded reactions contained 50 µM ThT in PBS and were monitored under quiescent conditions at 5-min intervals.

We next investigated whether BB-6 and HS-31 could also inhibit elongation-dominated seeded αSyn growth using the previously characterized twisted F65 fibril polymorph [14]. In the presence of 2 µM preformed F65 seeds, 20 µM αSyn monomer exhibited rapid aggregation kinetics characteristic of an elongation-dominated reaction (Fig. 5C,D), consistent with seeded assay regimes in which fibril growth is dominated by monomer addition [28]. Addition of either miniprotein reduced the initial slope of the ThT fluorescence traces in a concentration-dependent manner over 0–20 µM binder, and the approximately linear decrease in initial growth rate was consistent with stoichiometric sequestration of monomeric αSyn (Fig. 5E). This behavior resembles the previously established AS69-mediated inhibition of fibril elongation by αSyn monomer sequestration [24].

Together, these findings demonstrate that BB-6 and HS-31 suppress spontaneous and elongation-dominated seeded ThT-positive αSyn assembly.

## Discussion

This study uses an experimentally characterized, functionally relevant αSyn conformation as a starting point for rapid *de novo* binder discovery [17,24,26]. Generative design and computational filtering [1,5,41], followed by cell-free expression and BLI screening against full-length αSyn, identified BB-6 from only 24 designs; dose–response BLI yielded a *K*_D_ of 60.1 nM (Fig. 1). Complementary phage-display selection and sequencing of a 1,000-design library expanded the binder repertoire (Fig. 2). BB-6 and HS-31 have distinct predicted scaffold architectures, suggesting that functionally relevant recognition can be transferred to new proteins without preserving the AS69 sequence, scaffold or disulfide-linked homodimeric architecture.

The choice of a functionally characterized β-hairpin N-terminal to the NAC region distinguishes this strategy from recent fibril-derived design approaches [15,16]. These complementary studies illustrate how structural templates can direct recognition toward different αSyn conformational states.

Independent solution-phase FIDA measurements yielded an apparent *K*_D_ of 31 nM for BB-6–esmGFP2 interacting with full-length αSyn, close in magnitude to the 33 nM BLI estimate for recombinant His-tagged BB-6 (Figs. 2E and 3C). Despite different construct formats and measurement configurations, these complementary approaches support nanomolar recognition of soluble full-length αSyn.

The agreement among the computationally targeted segment (residues 35–56), the AS69-bound β-hairpin core within this segment (residues 37–54), BB-6 chemical footprinting (predominantly residues 34–60) and residue-resolved NMR mapping of BB-6 and HS-31 (predominantly residues 35–60) provides orthogonal support for recognition of the intended region within full-length αSyn (Fig. 4A,C). CD further supports binding-associated increases in ordered secondary structure (Fig. 4D). Together, these complementary measurements support regional recognition and binding-associated secondary-structure changes consistent with the structure-guided design rationale.

An additional consideration in targeting the αSyn β-hairpin was the presence of familial Parkinson’s disease-associated substitutions within this region. E46 and A53 were deliberately not designated as target interaction residues during computational design to reduce reliance on these positions. Consistent with this design rationale, both BB-6 and HS-31 retained nanomolar binding to the E46K and A53T variants despite the charge reversal and altered side-chain chemistry introduced by these substitutions, respectively (Supplementary Fig. S5) [10,18,19]. These findings illustrate the potential of structure-guided generative design to accommodate disease-associated sequence variation within a targeted epitope.

Both miniproteins prolonged the lag phase of spontaneous ThT-positive assembly at a 1:10 binder:αSyn ratio, while individual duplicate traces showed no substantial ThT fluorescence increase at 1:2 and 1:1 over 140 h (Fig. 5A,B). Seeded growth was also suppressed in a concentration-dependent manner, with mean initial rates reduced by approximately half at 1:2 and by more than 90% at 1:1 (Fig. 5C–E). These observations show that target-region recognition translated into suppression of both spontaneous and seeded αSyn assembly.

The aggregation assays suggest two inhibition regimes. During spontaneous aggregation, BB-6 and HS-31 substantially delayed ThT-positive assembly at substoichiometric binder:αSyn ratios, whereas the elongation-dominated F65 seeded-growth assay produced an approximately linear reduction in initial growth rate that is consistent with stoichiometric monomer sequestration. This distinction mirrors the AS69 mechanism: AS69 limits fibril elongation by reducing the concentration of free monomer and the AS69–αSyn complex itself suppresses secondary nucleation substoichiometrically [24]. Because BB-6 and HS-31 engage an overlapping αSyn region and inhibit both spontaneous and elongation-dominated seeded growth, they may also reproduce the AS69-like inhibitory-binder–monomer mechanism during nucleation.

Thermal robustness provides a practical benefit of the compact single-chain designs. AS69 is a disulfide-linked homodimer whose Cys-28 linkage contributes to high-affinity binding, with reported melting temperatures of approximately 37 °C free and 49 °C in complex with αSyn [27]. Free HS-31 had an apparent melting temperature of approximately 76 °C, whereas free BB-6 did not complete an unfolding transition below 90 °C (Fig. 4E). These findings highlight the substantially greater thermal stability of the designed single-chain miniproteins relative to the reported thermal stability of AS69.

Fusion compatibility is an important consideration in the design of β-strand-augmenting miniproteins, as their termini may lie close to the target-binding interface, imposing steric or conformational constraints upon fusion [27]. PD-52 exhibited negligible binding following C-terminal Fc fusion despite nanomolar affinity in its His-tagged format, whereas BB-6 retained target recognition following fusion to either Fc or esmGFP2 (Figs. 2E and 3C). These scaffold-dependent differences highlight the value of incorporating terminal positioning and linker geometry into computational design to improve compatibility with diverse therapeutic and biophysical formats.

Beyond high-affinity target recognition, low nonspecific binding is an important property of therapeutically relevant binders. Remarkably, BB-6 exhibited low polyreactivity scores in both His-tagged and Fc-fused formats, comparable to those of panitumumab, a highly specific therapeutic antibody, in the sensitive baculovirus-particle ELISA (Fig. 2D). These results highlight the potential of de novo designed miniproteins to combine high-affinity target recognition with favorable specificity profiles.

Taken together, these findings show how prior structural and mechanistic knowledge can guide generative design toward functional recognition of an IDP. Distinct predicted miniprotein scaffolds combined nanomolar recognition of full-length αSyn, regional epitope engagement, thermal robustness and suppression of spontaneous and seeded assembly. This αSyn proof of concept, alongside advances in IDP and intrinsically disordered region (IDR) binder design [6,7], suggests that locally defined conformations may provide templates for other disordered targets without requiring a stable tertiary fold. Structures involving natural partners, engineered binders or other ligands may be particularly useful when recognition is linked to functional modulation.

## Methods

### αSyn miniprotein design and computational prioritization

The αSyn segment comprising residues 35–56, encompassing the AS69-bound β-hairpin core (residues 37–54), was extracted from the experimentally determined AS69–αSyn complex (PDB: 4BXL) and used as the structural input for Latent-X1 [4,17]. Residues E46 and A53 were not designated as target interaction residues during Latent-X1 design to accommodate the disease-associated E46K and A53T substitutions within the targeted segment. A total of 90 miniprotein designs were generated using Latent-X1, of which 24 were selected for direct experimental screening following computational filtering and structure-guided prioritization. Candidate complexes were evaluated using ipTM > 0.8, min-iPAE < 1.0 Å and complex RMSD < 2.0 Å following independent Chai-1 refolding [29]. A composite score incorporating binder pTM, min-iPAE and complex RMSD, together with visual inspection of strand pairing, side-chain complementarity and steric clashes, was used for structure-guided prioritization [4,9].

The phage-display library contained 1,000 Latent-X designs, most close to 100 amino acids in length. Its manifest shared BB-6 with the initial 24-design panel; the other 23 initial designs were not present in this library.

Predicted miniprotein–αSyn complexes were visualized in PyMOL. To quantify backbone contacts at the predicted β-strand augmentation interfaces, intermolecular backbone nitrogen–oxygen atom pairs in either chain direction were counted using a distance cutoff of 3.5 Å. Target residues were mapped to full-length αSyn numbering (residues 35–56). These contacts were used as a geometric indicator of potential backbone hydrogen bonding.

### Cell-free expression and initial BLI screening

Selected designs were codon optimized for cell-free protein expression using the Onava platform, and synthetic DNA fragments encoding the designed miniproteins were obtained from Abstract Bio. Expressed miniproteins were captured directly on BLI biosensors and screened with 1 µM full-length human αSyn (residues 1–140). Association and dissociation phases were 200 and 300 s. A response exceeding 0.25 nm defined a screening hit. Dose-dependent characterization of BB-6 used seven twofold αSyn dilutions from 1 µM to 15.62 nM. Experiments were performed in duplicate.

### Phage-display library construction and selection

The DNA oligonucleotide pool encoding the 1,000 computationally designed miniproteins was synthesized by Twist Bioscience and cloned into the ONA-PM3 phagemid for genotype-linked display on M13 filamentous phage [43]. Two rounds of affinity selection were performed against 10 nM biotinylated full-length human αSyn, with matched no-antigen selections processed in parallel. In each round, phage were incubated with the biotinylated synuclein for 1 h at room temperature in phosphate-buffered saline (PBS) containing Tween-20 (PBST), captured on streptavidin-coated magnetic beads (Thermo Fisher, cat. no. 65002), washed six times in round 1 and ten times in round 2 with PBST, and eluted at low pH. Phagemid DNA from the second-round antigen-selected and no-antigen pools was amplified by polymerase chain reaction using barcoded primers for sequencing.

### Oxford Nanopore sequencing and enrichment analysis

Barcoded amplicons recovered from the antigen-selected and no-antigen phage pools were sequenced on an ONT MinION and analyzed using the Onava sequencing analysis platform. Reads were quality-filtered (Q ≥ 20) and adapter-trimmed using porechop_abi. Inserts of 165–315 nt were extracted between the expected flanking sequences in either orientation and translated. Amino acid sequences of 55–105 residues were retained, excluding sequences containing stop codons or ambiguous residues. Sequences were assigned to the reference design library based on exact amino acid identity or unambiguous nearest-sequence matching within three amino acid edits.

Read-count enrichment was calculated as log₂[(c₁₀ + 1)/(c₀ + 1)], where c₁₀ and c₀ represent design-assigned read counts from the 10 nM αSyn selection and no-antigen control, respectively, with a pseudocount of one. Read counts were used without unique molecular identifier (UMI) deduplication or normalization to pool size. Sequence abundance was represented as log₁₀(c₁₀ + 1). Enrichment scores were used as descriptive measures to support candidate prioritization for subsequent experimental validation.

### Recombinant protein expression, polyreactivity assessment and BLI characterization

The four designs were produced by GenScript as C-terminally His-tagged proteins using a cell-free expression workflow and as C-terminal Fc fusions using the TurboCHO HT mammalian expression platform. BB-6-Fc was purified using AmMag Protein A magnetic beads and supplied in PBS, pH 7.2; the corresponding GenScript lot-release summary reported purity above 95% by capillary electrophoresis–sodium dodecyl sulfate (CE-SDS) under nonreducing conditions. Protein-quality analyses comprised reducing SDS-PAGE of the miniprotein preparations and size-exclusion high-performance liquid chromatography (SEC-HPLC) of BB-6-Fc and LB-95-Fc (Supplementary Fig. S2). Purified proteins were used for BLI and BVP ELISA. BVP ELISA included all four His-tagged proteins, BB-6-Fc and, in a follow-up assay, LB-95-Fc. HS-31-Fc and PD-52-Fc were not tested because their 1 mL TurboCHO HT expression lots yielded insufficient qualified material.

BVP ELISA was performed by GenScript as a single-point polyreactivity assay at 350 nM protein in 0.5% bovine serum albumin (BSA) in PBS, pH 7.2. Measurements were performed in triplicate (*n* = 3). Figure 2D combines vendor-normalized assay summary scores and normalized standard deviations (SDs) from the available assay records, mapped to manuscript construct names without further in-house renormalization. BB-6 His and Fc values are vendor-reported normalized means with corresponding normalized SDs. Bococizumab and Panitumumab are the positive and negative antibody controls shown in Fig. 2D, respectively; the displayed Bococizumab score is 1.0. The displayed antibody controls derive from an Fc-format assay. Vendor outputs also included mean ELISA scores and average blank and sample optical densities (ODs).

For recombinant BLI on the Gator platform, C-terminally His-tagged binders were immobilized on Gator HIS-XT biosensors and challenged with soluble full-length wild-type αSyn in seven twofold dilutions from 2,000 to 31.25 nM; the available PD-52 traces comprised six concentrations (2,000–62.5 nM). Binding of C-terminally His-tagged BB-6 and HS-31 to full-length A53T and E46K αSyn was measured in duplicate using the same capture orientation and seven twofold αSyn dilutions from 2,000 to 31.25 nM; representative fits are shown. Fc fusions were captured on Protein A biosensors and challenged with soluble wild-type or A53T αSyn in seven twofold dilutions from 500 to 7.81 nM. In the reciprocal configuration, biotinylated full-length wild-type αSyn was immobilized on SA-XT biosensors and His-tagged binders were titrated over the same 500–7.81 nM range. These recombinant experiments used Gator K Buffer (cat. no. 120072), with 300 s association and 300 s or 600 s dissociation in analyte-free buffer. Protein A and His-capture probes were regenerated by three to four 5 s exposures to Gator regeneration buffer with salt (cat. no. 120012); SA-XT probes received two 5 s exposures to the regeneration buffer without salt (cat. no. 120063). Regeneration was followed by neutralization in the assay buffer. The 956 miniprotein served as a negative control in the supplementary configurations (Supplementary Fig. S3).

Kinetic parameters were obtained using the Gator instrument’s global 1:1 Langmuir fit, with association (kon) and dissociation (koff) rate constants shared across the concentration series in a joint nonlinear regression and *K_D_* calculated as koff/kon. Fit quality was assessed using R² and χ² together with direct inspection of the sensorgrams; fits with R² ≥ 0.99 and χ² < 1 were classified as high confidence. Failed fits, very low response amplitudes and non-monotonic concentration responses were excluded from quantitative affinity interpretation. Fc-capture and reciprocal values are reported as apparent affinities in their respective assay configurations. Surface presentation, capture geometry and rebinding can influence these estimates; monomeric αSyn contains a single designed epitope. A separate cell-free follow-up tested the four designs with 500 and 1,000 nM wild-type αSyn and 1,000 nM A53T αSyn; its single-dose fit estimates were treated as screening measurements rather than recombinant titration affinities (Supplementary Fig. S4). Experiments were performed in duplicate.

### Flow-induced dispersion analysis

BB-6 was genetically fused to esmGFP2 through a C-terminal GGGSGGGS linker, and gene fragments were ordered from Twist Bioscience. The BB-6–esmGFP2 fusion protein was expressed in cell-free reactions for 2 h at 37 °C followed by overnight incubation at room temperature. BB-6–esmGFP2 was purified by affinity chromatography. The pooled eluate was buffer-exchanged into PBS, pH 7.4, using 7 kDa molecular-weight-cutoff Zeba spin desalting columns.

FIDA measurements were performed on a Fida Neo instrument running software v3.0.4. Each 20 µL sample contained 59 nM purified BB-6–esmGFP2 (a 1:100 dilution of the purified eluate) and full-length αSyn in PBS, pH 7.4, supplemented with 0.05% Tween-20. αSyn was titrated from 300 to 0.13 nM in eight threefold serial dilutions with three technical replicate measurements per concentration. For each measurement cycle, uncoated capillaries were given an in-line high-sensitivity coating by sequentially flushing with 1 M NaOH, water, high-sensitivity coating solution and water at 3,500 mbar for 20 s per step, followed by rinsing and equilibration in assay buffer. Samples were injected at 50 mbar for 10 s and mobilized at 400 mbar for 180 s. Capillaries and buffers were held at 25 °C, the sample tray was held at 4 °C, and fluorescence was recorded with the Fida Neo 480 D detector using light-emitting diode intensity 1.0 and photomultiplier tube sensitivity 0.08.

FIDA traces were processed in Fida Neo using curve smoothing and the minimal two-species fit. The Rh1 values from the 24 αSyn-containing traces were fit to a 1:1 binding isotherm in which the measured diffusion coefficient was modeled as the population-weighted mean of the free and bound reporter species, 1/Rh,app = (1 − f)/Rh,free + f/Rh,bound, where f = [αSyn]/(*K*_D_ + [αSyn]) and [αSyn] denotes the added αSyn concentration. The fitted *K*_D_ is reported as an apparent value under this model; accounting explicitly for ligand depletion at the reporter concentration used may refine the equilibrium affinity. Three no-analyte runs were excluded from the isotherm because their fluorescence areas were approximately fourfold higher than the titration traces. Confidence intervals reflect technical measurement variability and were estimated from 2,000 bootstrap resamplings of the three measurements within each αSyn concentration. Structural Rh values were predicted from ESMFold2, Boltz-2 and OpenDDE-v1 models of free BB-6–esmGFP2 and the BB-6–esmGFP2–αSyn complex using the FidaBio PDB correlator, and the three predicted values were averaged for comparison with the fitted Rh values.

### Chemical protein footprinting and mass spectrometry

#### Sample preparation and radical labeling treatment

Chemical accessibility of full-length human α-synuclein (residues 1–140) was compared in the absence and presence of His-tagged BB-6 or BB-6-Fc using Immuto Scientific’s covalent-labeling and mass spectrometry platform. Proteins were mixed at a 1:1 binder:αSyn molar ratio. Complexes were equilibrated for 60 min at room temperature before labeling. Next, a proprietary buffer was added, and the protein complexes were labeled with trifluoromethyl (•CF₃) and hydroxyl (•OH) radicals and, separately, by acetylation, using a proprietary process. Following labeling and cleanup, α-synuclein proteins were digested with multiple proteases overnight at 37 °C. Following enzymatic digestion, samples were quenched with trifluoroacetic acid (TFA), subjected to solid-phase extraction using C18 StageTips, and analyzed using data-dependent acquisition with an Orbitrap Exploris 240 mass spectrometer. Each condition was processed in four independent replicates alongside matched unlabeled controls.

#### Liquid chromatography–tandem mass spectrometry (LC-MS/MS) acquisition

A 32 min chromatographic gradient from 2 to 40% acetonitrile with 0.1% formic acid was used for separation over a 2 µm, 15 cm Easy-Spray PepMap C18 column from Thermo Fisher Scientific. A top-10 data-dependent acquisition was performed. MS1 parameters were as follows: 60,000 resolving power, scan range 350–1,200 m/z, and normalized automatic gain control (AGC) target 300%. MS2 parameters were as follows: charge states 2–6, quadrupole isolation window 2 Da, higher-energy collisional dissociation (HCD) stepped collision energy 20/30%, maximum injection time 150 ms, and dynamic exclusion 6 s.

#### Radical labeling data analysis

For the epitope map, raw mass spectrometry data files were searched against the α-synuclein amino acid sequence using a proprietary database search engine. Protease cleavage was defined as K, R, F, W, Y, M, L, H (except before proline) to account for the sequential multi-protease digestion. Up to four missed cleavages were allowed. Peptides were identified using MS and MS/MS spectra, setting a 1% false discovery rate (FDR) cutoff. For binding-site analysis, changes in chemical accessibility were assessed by comparing summed normalized intensities for α-synuclein in the presence and absence of the binders. Binding-associated protection was evaluated at peptide and residue levels relative to unbound αSyn.

### NMR spectroscopy

¹H–¹⁵N HSQC spectra were acquired at a proton frequency of 900 MHz for uniformly ¹⁵N-labeled full-length αSyn (50 µM; 200 µL sample volume) in the absence and presence of unlabeled HS-31 or BB-6 (60 µM; 1:1.2 αSyn:binder) in PBS, pH 7.4. This residue-resolved HSQC-based mapping follows an approach previously used to characterize the interaction of αSyn with AS69 [17]. The analyses reported here use spectra acquired at 10 °C. Residue-resolved peak-height ratios and weighted chemical-shift perturbations were used to localize binding-associated effects. Chemical-shift perturbations were calculated as Δδ = √{[(ΔδH)² + (0.14ΔδN)²]/2}, where ΔδH and ΔδN are the differences in ¹H and ¹⁵N chemical shifts relative to free αSyn. Free-state resonances lost or unassignable after binder addition were not assigned zero perturbation values. Complete 10 °C spectral overlays are provided in Supplementary Fig. S6.

### Far-ultraviolet CD spectroscopy and thermal denaturation

Far-ultraviolet CD spectra were measured on a JASCO J-815 spectropolarimeter in a 1-mm quartz cuvette (Hellma) using 10 µM of each protein, including each component of the equimolar αSyn–binder mixtures. The buffer was 20 mM sodium phosphate, 50 mM NaCl, pH 7.2, and spectra were recorded at 20 °C. Spectra were measured for free αSyn, free HS-31, free BB-6 and the corresponding equimolar αSyn–binder mixtures. The binding-associated difference spectrum was calculated as the spectrum of the mixture minus the sum of the spectra of the free components. Melting curves were recorded at 220 nm from 20 to 90 °C with a heating rate of 1 °C min⁻¹. Apparent melting temperatures for HS-31 were derived from fits to a two-state unfolding model.

General considerations for interpreting temperature-dependent CD and unfolding transitions are described by Greenfield [44]. The reported values are apparent transition temperatures; the BB-6 data were not used to extrapolate a melting temperature above the measured range.

### Dynamic light scattering

Dynamic light scattering (DLS) was measured using a Prometheus Panta instrument (NanoTemper, Germany) as a solution-quality check for BB-6 and HS-31. Autocorrelation and size-distribution plots are shown in Supplementary Fig. S7. The measurements were used qualitatively to assess sample homogeneity and were not used to assign molecular stoichiometry.

### Spontaneous αSyn aggregation ThT assay

*Spontaneous αSyn* aggregation kinetics were monitored by ThT fluorescence in 96-well half-area black/clear flat-bottom polystyrene non-binding-surface microplates (Corning, #3881). The buffer was 20 mM sodium phosphate, 50 mM NaCl, pH 7.2, in the presence of 0.05% NaN₃ and 20 µM ThT. αSyn was used at 50 µM and HS-31 or BB-6 was added at binder:αSyn molar ratios of 1:10, 1:4, 1:2 and 1:1. ThT fluorescence was recorded on a BMG FLUOstar Omega microplate reader using BMG Reader Control software at 37 °C with excitation/emission settings of 448–10/482–10 nm. The plate was shaken at 500 rpm for 5 min within every 10-min measurement cycle. Duplicate kinetic traces were recorded for each condition for approximately 140 h.

### Preparation of F65 αSyn seeds

F65 fibrils were prepared from 100 µM αSyn according to a published protocol [14] by incubation for 2 weeks at 37 °C and 600 rpm in 20 mM 2-(N-morpholino)ethanesulfonic acid, 150 mM NaCl, 1 mM ethylenediaminetetraacetic acid (EDTA) and 0.05% NaN₃, pH 6.5. Following incubation, the sample was centrifuged for 30 min at 16,000 × g and 20 °C, the supernatant was removed, and fibrils were resuspended to 100 µM in monomer equivalents in PBS. To generate seeds, samples were sonicated using a UP200St VialTweeter sonicator (Hielscher Ultrasonics) at 40% amplitude with alternating 1-s on/off pulses for a total sonication time of 2 min.

### Elongation-dominated seeded growth assay

Aggregation kinetics of wild-type αSyn in the presence and absence of the designed binders were investigated using a ThT assay. Samples were measured in Corning 96-well half-area non-binding plates (3686) in triplicate at 45 µL per well using a FluoSTAR Omega plate reader (BMG) with 448–10/482–10 excitation/emission filters and bottom reading every 5 min under quiescent conditions. For the elongation-dominated seeded growth assay, αSyn monomer (20 µM final concentration) was mixed with increasing concentrations of each binder (0, 0.5, 1, 2, 5, 10 and 20 µM), spanning substoichiometric to equimolar binder:αSyn ratios, and ThT (50 µM final concentration) in PBS (VWR). The reaction was initiated by addition of preformed F65 seeds at a final concentration of 2 µM in monomer equivalents. Initial slopes were calculated by linear regression over 0.25–2.5 h for the quantitative comparison shown in Fig. 5E.

### Statistical treatment

Seeded aggregation measurements were performed in technical triplicate and are reported as mean ± standard deviation for the initial-slope analysis. Spontaneous aggregation measurements were performed in duplicate, with individual kinetic traces presented.

BLI experiments were conducted in duplicate; reported dissociation constants are estimates from representative concentration-dependent kinetic fits. BVP ELISA measurements were performed in triplicate and are summarized as vendor-normalized assay scores with corresponding normalized standard deviations.

### Limitations of the study

Chemical protein footprinting and residue-resolved NMR spectroscopy support recognition of the intended αSyn region, but these regional epitope-mapping experiments do not identify the direct miniprotein–αSyn contact residues or establish the predicted intermolecular β-strand register, hydrogen-bonding network or bound αSyn conformation. CD spectroscopy further supports binding-associated gains in ordered secondary structure, but the relative α-helical and β-sheet contributions to the difference spectra cannot be assigned precisely from CD alone. Higher-resolution structural characterization will be needed to determine whether the designed models capture the atomic details of the bound complexes.

The aggregation assays establish that BB-6 and HS-31 suppress spontaneous and seeded ThT-positive αSyn assembly, but the underlying microscopic inhibitory steps remain unresolved. Affinities measured against isolated soluble αSyn species do not define binder occupancy during aggregation because the relative concentrations of monomeric, oligomeric and fibrillar species change during the reaction, and the concentrations of transient on-pathway oligomers remain unknown [15,42]. The binders also retained nanomolar affinity for A53T and E46K αSyn, but direct aggregation assays with these disease-associated variants will be required to determine whether retained binding translates into inhibition of mutant αSyn assembly.

The current developability assessment was limited to a single-point BVP ELISA, a subset of purified His-tagged and Fc-fused formats, and in vitro binding and aggregation assays. Fc-capture and reciprocal BLI values are configuration-dependent apparent affinities, and fusion compatibility was scaffold-dependent, as illustrated by the loss of productive binding for PD-52 after C-terminal Fc fusion. Broader specificity, manufacturability and activity testing will be required to evaluate therapeutic developability.

## Data availability

The amino acid sequences, predicted structural models and experimental datasets supporting this study will be made publicly available through Zenodo upon publication to facilitate independent validation, benchmarking and further protein engineering. The repository DOI will be provided upon deposition.

## Acknowledgments

We thank Hetal Marble and Alex Farahani for project planning, coordination and helpful discussions. We also thank Hasse Hedeby, Matthew Peterfreund, Elnaz Zeynaloo, Mark Keegan, Henrik Jensen, Simon Kohl, Sergi Padilla Parra, David Scott, Shawn Morel, Daniel Diaz, Adam Richard Klivans, Marius Wiggert, Gina El Nesr and Dorothee Kern for their time and consideration of earlier drafts of the manuscript and for helpful discussions.

We used OpenAI Codex and GPT Rosalind, Astra and Sol models to assist with selected data-processing scripts, generation of figure schematics, and grammar edits. All analyses, figures and manuscript text were reviewed and edited by the authors.

## Supplementary Information

### Supplementary Note 1 Binding-associated secondary-structure changes by far-ultraviolet CD

CD spectroscopy was used to characterize the secondary structure of the free miniproteins HS-31 and BB-6, as well as structural changes upon binding to α-synuclein (αSyn) (Fig. 4D). The CD spectrum of free BB-6 features minima at 208 and 222 nm, in line with an α-helical component in the protein design. Similarly, free HS-31 displays a minimum at 222 nm and a shoulder at 208 nm, also consistent with substantial α-helical structure. In contrast, free αSyn exhibits a minimum at 199 nm, reflecting its intrinsically disordered nature. Upon mixing equimolar amounts of either binding protein with αSyn, the helical fingerprint is preserved.

To identify structural changes upon binding, the CD signal gained upon complex formation was calculated by subtracting the sum of the spectra of the free components from the spectrum of the mixture. For both HS-31 and BB-6, the gained signal changes from a positive signal near 200 nm to a negative signal in the 210–225 nm range, consistent with a binding-associated gain of ordered secondary structure. The negative signal, with a minimum around 215–220 nm, is consistent with a gain of β-sheet structure, although the relative contributions of α-helical and β-sheet structure to the difference spectrum cannot be determined precisely from these data alone.

---

**Supplementary Figure S1.**
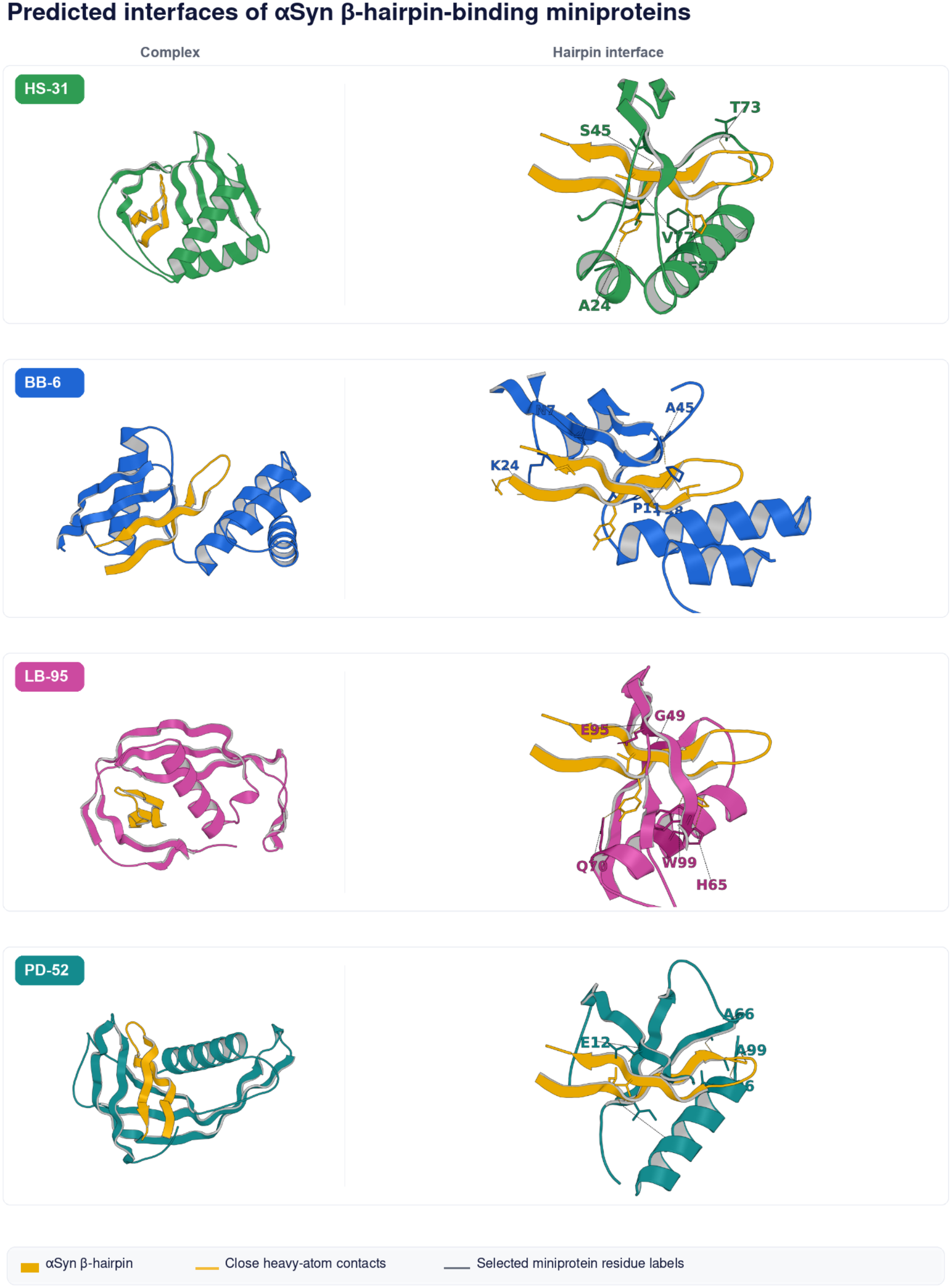
Predicted molecular interfaces of αSyn target-segment-binding miniproteins. Structural models of HS-31 (green), BB-6 (blue), LB-95 (magenta) and PD-52 (teal) in complex with the αSyn segment (gold, residues 35–56). Overall complexes (left) and enlarged interface views (right) illustrate predicted β-strand augmentation. Selected miniprotein residues are labeled, and close intermolecular heavy-atom contacts are indicated by gold lines. BB-6 labels follow structural-model numbering, which includes an additional N-terminal methionine relative to the 99-residue design sequence in Supplementary Table S1.

**Supplementary Figure S2.**
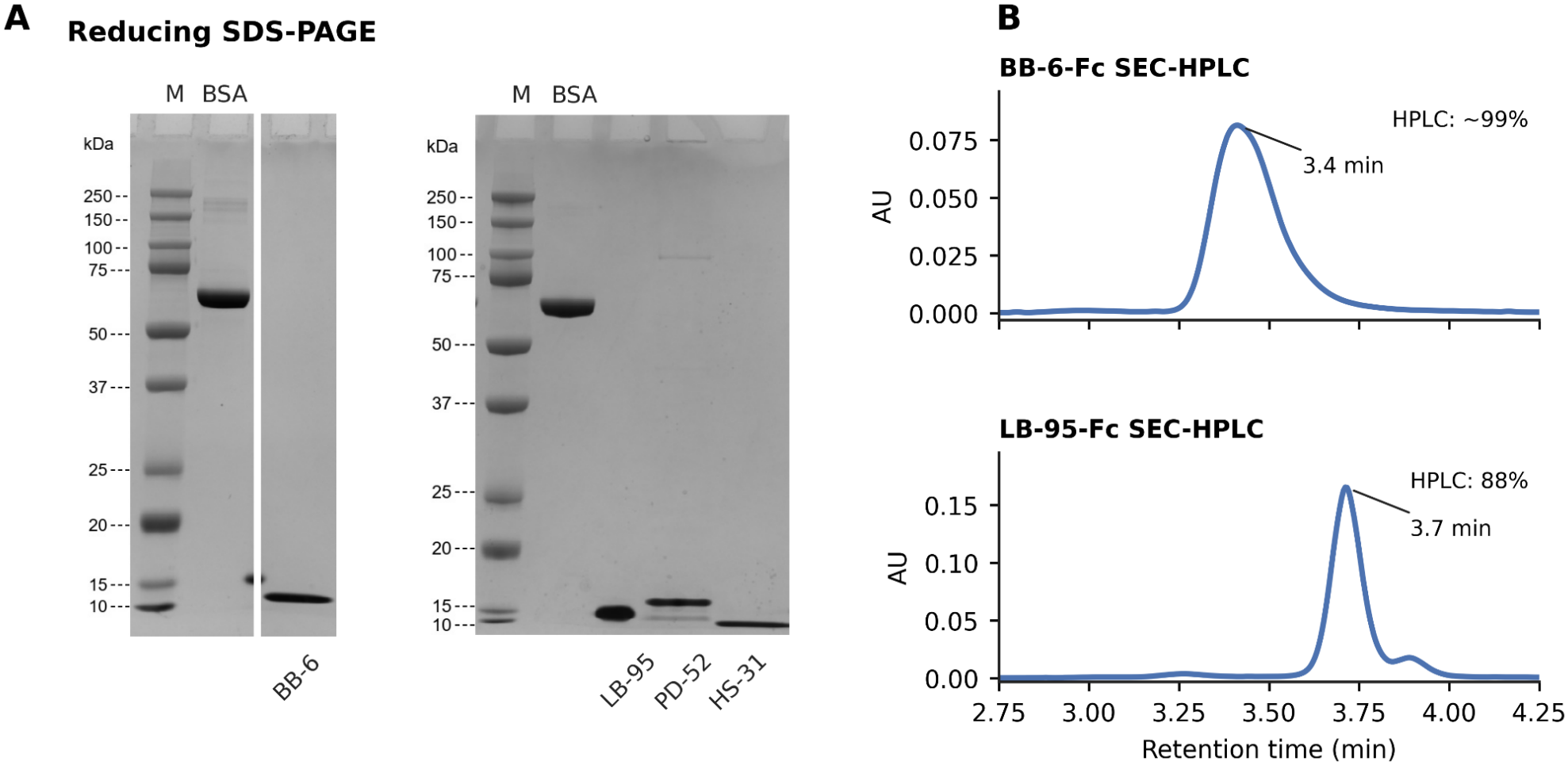
Protein-quality analysis of recombinant miniproteins. (A) Reducing SDS-PAGE images of BB-6, LB-95, PD-52 and HS-31 preparations. M, molecular-weight marker; BSA, bovine serum albumin. (B) SEC-HPLC profiles of BB-6-Fc (top) and LB-95-Fc (bottom), annotated with SEC-HPLC values of approximately 99% and 88% and retention times of 3.4 and 3.7 min, respectively.

**Supplementary Figure S3.**
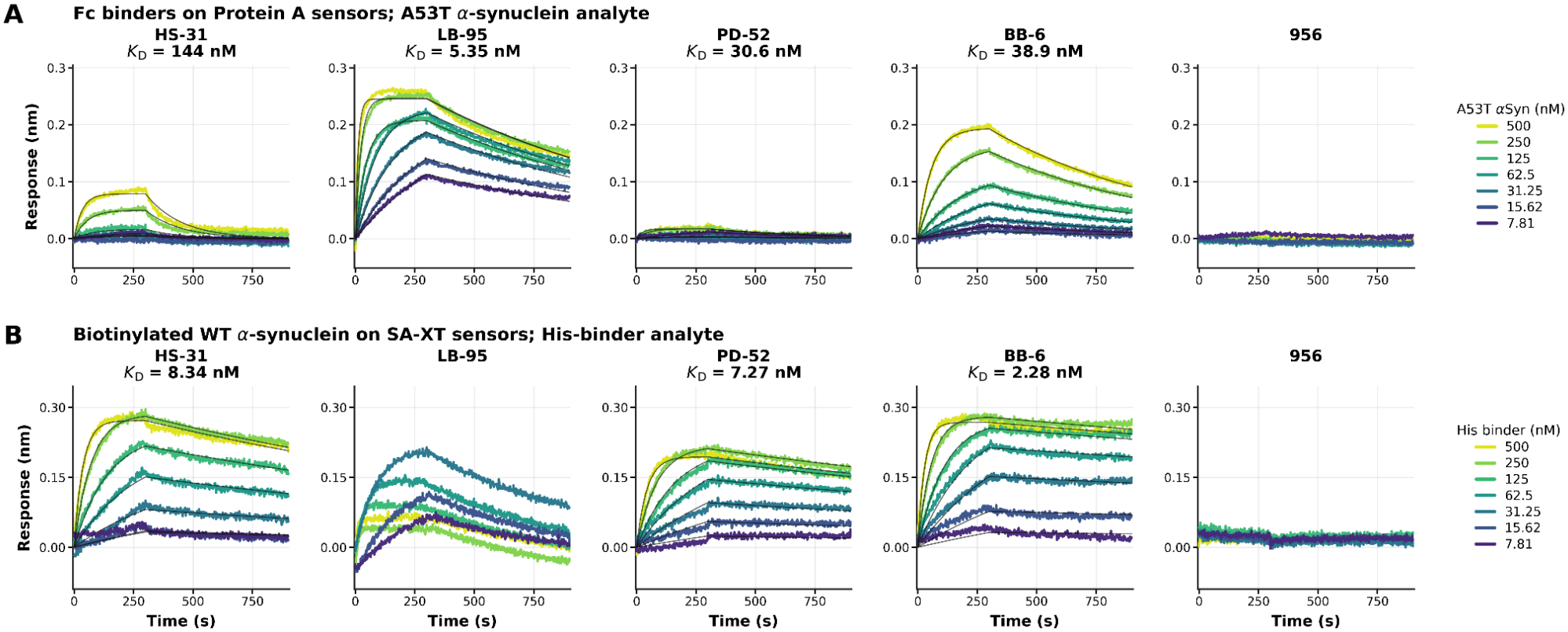
Recombinant biolayer interferometry (BLI) validation against A53T α-synuclein (αSyn) and reciprocal biotin-captured wild-type (WT) αSyn. (A) C-terminal Fc-fused binders were captured on Protein A biosensors and titrated with soluble full-length A53T αSyn. (B) Biotinylated full-length WT αSyn was captured on SA-XT biosensors and titrated with C-terminally His-tagged binders. The 956 miniprotein was used as a negative control and was included in both orientations. Solid colored traces show measured sensorgrams; black traces show instrument-derived kinetic fits. Dissociation constant (*K_D_*) labels report instrument-fit estimates and are omitted for the 956 control and reciprocal-capture LB-95, whose responses were non-monotonic with concentration. The displayed 30.6 nM estimate for PD-52-Fc binding to A53T αSyn is not interpreted quantitatively because of its very low response amplitude and poor fit (R² = 0.8264). Fc-capture and reciprocal values are configuration-dependent apparent affinities.

**Supplementary Figure S4.**
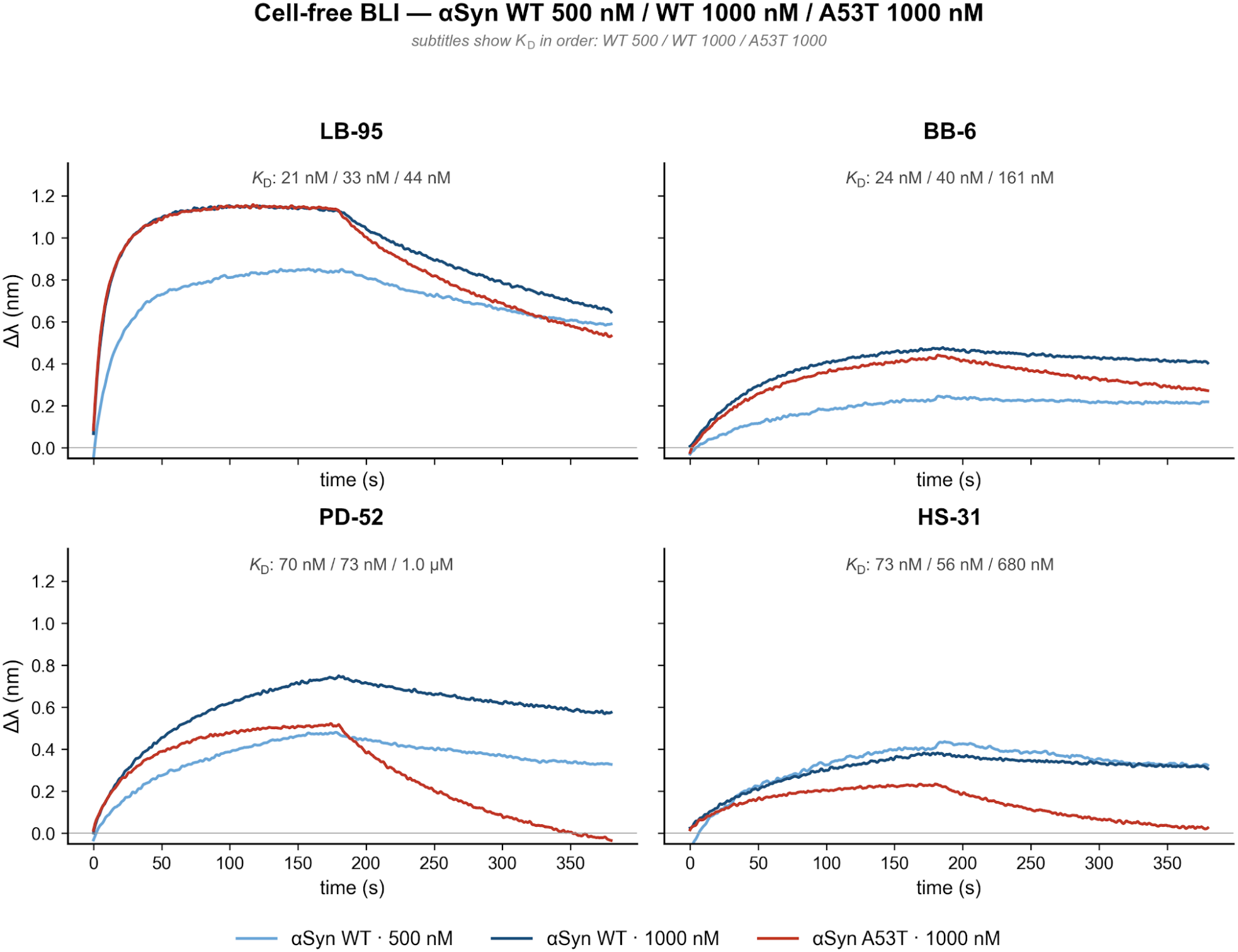
Cell-free follow-up of the four phage-selected designs. Measured biolayer interferometry (BLI) sensorgrams with fit-derived dissociation constant (*K_D_*) estimates for soluble full-length wild-type α-synuclein (αSyn) at 500 and 1,000 nM and A53T at 1,000 nM. These single-dose fitted values are screening estimates, separate from the initial 24-design discovery screen and the recombinant titrations in Fig. 2E.

**Supplementary Figure S5.**
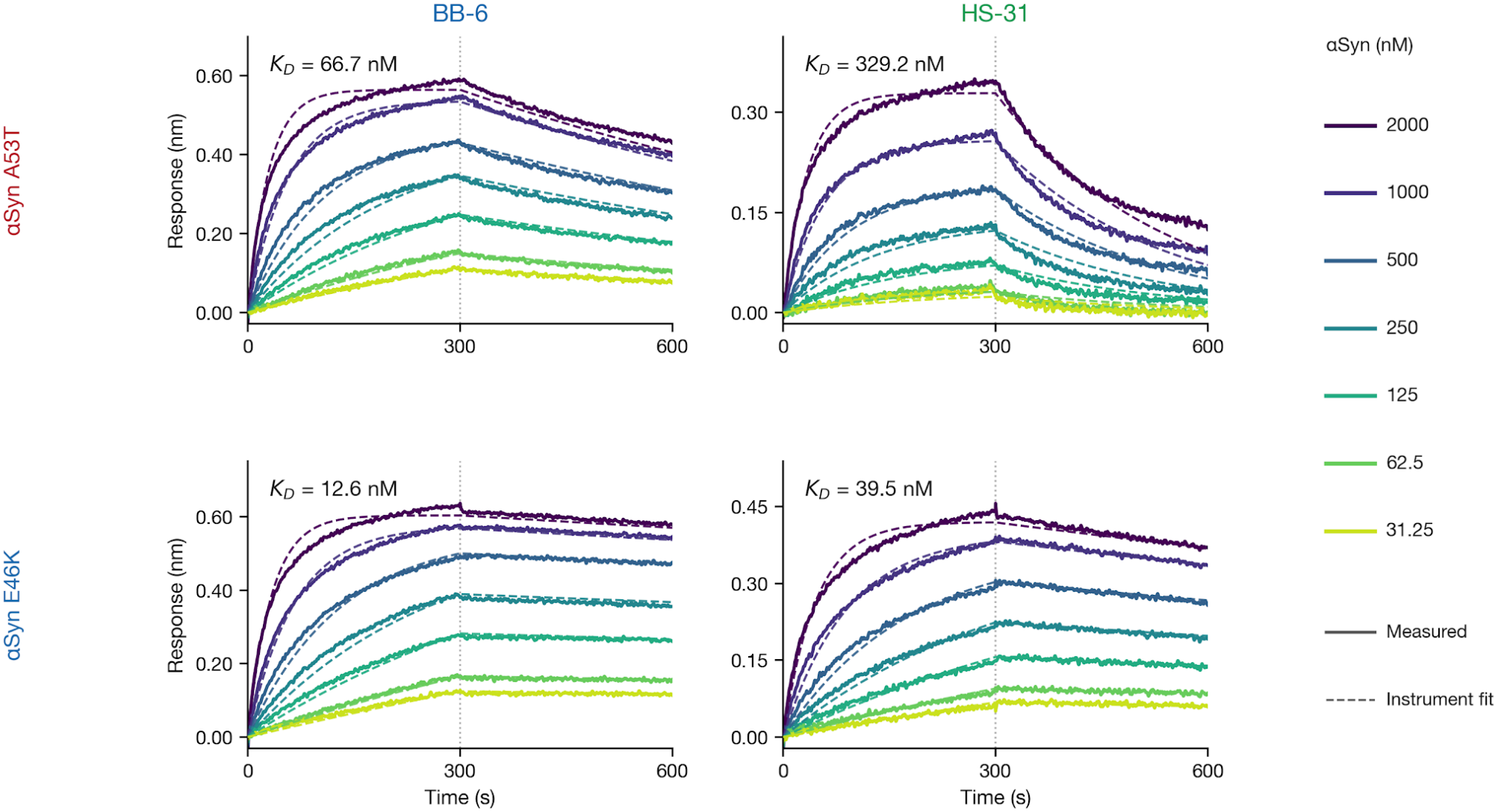
Binding of BB-6 and HS-31 to disease-associated αSyn variants. Biolayer interferometry (BLI) sensorgrams showing concentration-dependent binding of C-terminally His-tagged BB-6 (left) and HS-31 (right) captured on HIS-XT biosensors to full-length human αSyn A53T (top) and E46K (bottom) variants. Measurements were performed in duplicate using seven twofold serial dilutions of αSyn ranging from 31.25 to 2,000 nM; representative fits are shown. Solid traces represent experimental measurements, and dashed traces represent instrument-derived kinetic fits. Vertical dotted lines indicate the transition from association to dissociation. Dissociation constants are indicated in each panel.

**Supplementary Figure S6.**
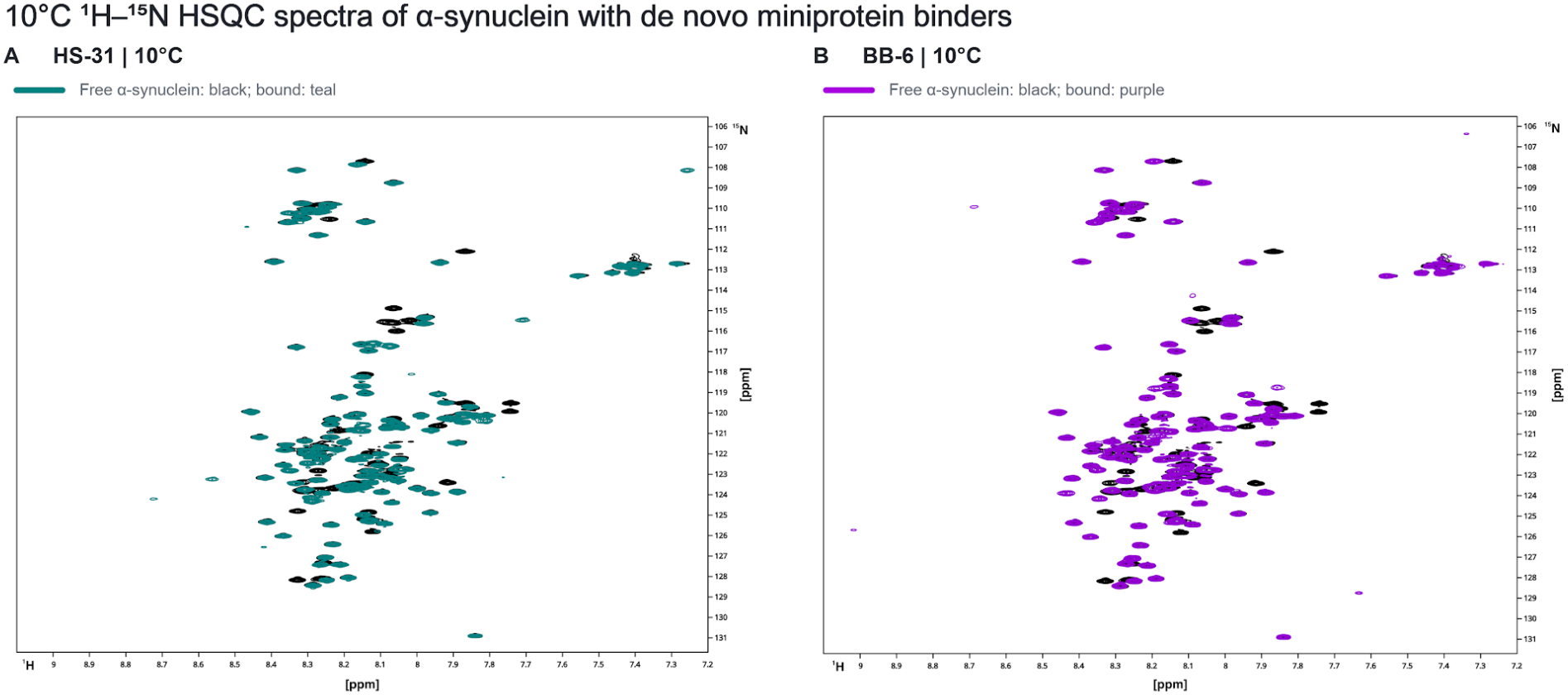
10 °C ¹H–¹⁵N HSQC spectra of α-synuclein (αSyn) with HS-31 and BB-6. Free uniformly ¹⁵N-labeled αSyn is shown in black and binder-containing spectra in teal (HS-31) or purple (BB-6). These spectra underlie the residue-level analysis in Fig. 4C.

**Supplementary Figure S7.**
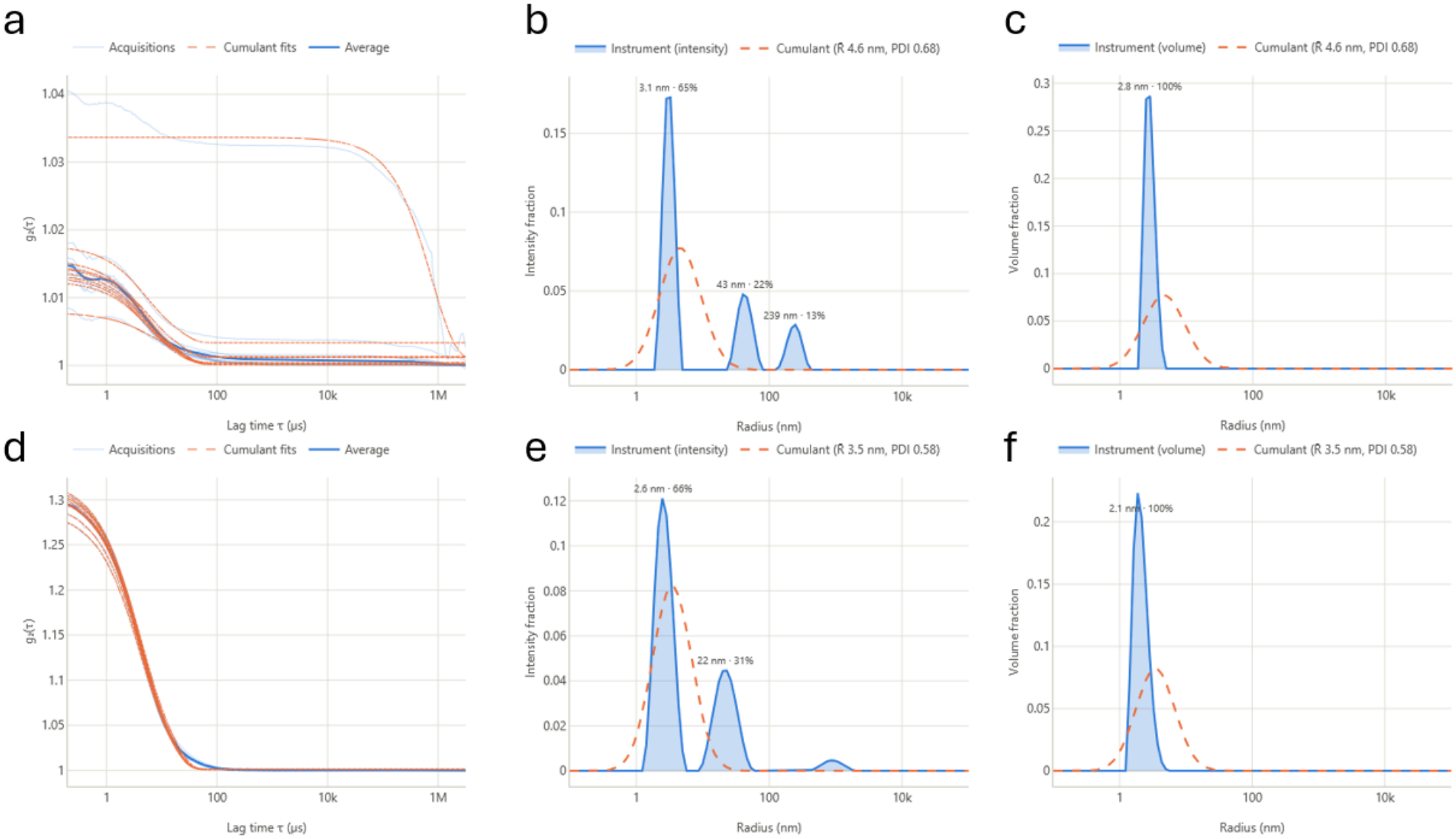
DLS analysis of BB-6 and HS-31 preparations. Autocorrelation curves and intensity- and volume-weighted size distributions are shown. The profiles were used as solution-quality information rather than as a definitive oligomer-state measurement. PDI, polydispersity index; R, radius.

**Supplementary Table S1.** Sequences of the four phage-selected designs. Amino-acid sequences and design identifiers are reproduced from the campaign read-count table. These are design sequences and do not specify expression tags, linkers, Fc junctions or maturation substitutions. BB-6 and HS-31 aliases are those used in the source campaign and characterization manuscript.

| **Hit** | **Amino acid sequence** |
|---|---|
| BB-6 | ATFEVNIKLP GVDKNYTVEA RTKKEAGEKA AAELKKETNG QIEAEVFETK EEFVEWAAAV LAEKVKKGET TLEEATKILA KEAGISEEEA KEKILAHMK |
| HS-31 | ATSVTLTGSD ATSFKSAIST LASASPTVAT SSSSVTIAGT TYSVSSATLD SSASSAFNTL VGFVDKYAGS SWTNFVVDTA AGTITVSNSD GTTTTISAAA |
| LB-95 | APKKFVPSGE KQNVDNVHLY EVTFQMLYDY TNDEGKEFKK GQQFSVEVGA TEDMTREEIA HLAAHAVEDQ QGIPASYLEV K<sub>D</sub>IRYVRPLG TLEVEMGTWE |
| PD-52 | AQVKVGDKLD AEFPKSDGSV EVVPVEVTAV TPKTAEVPDL GVTASYDLVD LTPTSPATLY GSPIEAMKGI TNFKTSSPLP ADVEEGIQQG VLEGELAKAA |

**Supplementary Table S2.** Experimental and computational characterization of the four phage-selected designs. NT, not tested; NR, reliable affinity not established. Affinities are representative *K*_D_ values for the indicated assay format; Fc-fused values are apparent in the Protein A-capture configuration; BVP scores are vendor-normalized means. Thermal transitions were characterized for BB-6 and HS-31. Latent-X metrics are reported as exported; the BB-6 export includes an additional N-terminal methionine relative to the 99-residue design sequence. Binder pLDDT is reported on the 0–1 scale used in the export. All four designs passed the exported in-silico filter; ipTM was not reported in the available exports.

| **Property** | **BB-6** | **HS-31** | **LB-95** | **PD-52** |
|---|---|---|---|---|
| **Latent-X design ID** | bullish_bunsen-6 | happier_strutt-31 | lucid_brenner-95 | popular_doppler-52 |
| **Sequence length (aa)** | 99 | 100 | 100 | 100 |
| **10 nM αSyn reads** | 39 | 457 | 907 | 1,048 |
| **No-antigen reads** | 0 | 3 | 7 | 10 |
| **log<sub>2</sub> read enrichment** | 5.32 | 6.84 | 6.83 | 6.58 |
| **His-tagged *K*<sub>D</sub> (nM)** | 33.0 | 106 | NR | 52.8 |
| **C-terminally His-tagged A53T KD (nM)** | 66.7 | 329.2 | — | — |
| **C-terminally His-tagged E46K KD (nM)** | 12.6 | 39.5 | — | — |
| **Fc-fused apparent *K*<sub>D</sub> (nM)** | 5.1 | 23.1 | 2.9 | NR |
| **His-tagged BVP score** | 0.034 | 0.435 | 0.079 | 0.100 |
| **Fc-fused BVP score** | 0.081 | NT | 0.507 | NT |
| **Free-state apparent Tm (°C)** | Incomplete transition at 90 | 76 | NT | NT |
| **Latent-X binder pTM** | 0.91 | 0.93 | 0.94 | 0.91 |
| **Latent-X binder pLDDT** | 0.92 | **0.92** | **0.94** | **0.92** |
| **Latent-X ipTM** | **Not reported** | **Not reported** | **Not r**eported | Not reported |
| **Latent-X min-iPAE (Å)** | 0.39 | 0.33 | 0.39 | 0.39 |
| **Latent-X complex RMSD (Å)** | 0.55 | 0.88 | 0.97 | 0.90 |

**Supplementary Table S3.** Predicted intermolecular backbone contacts. Backbone N–O contacts at distances ≤3.5 Å in the four Latent-X structural models. Counts are atom pairs, not unique residue pairs. αSyn residue numbers refer to full-length αSyn. The modeled target segment spans residues 35–56, encompassing the 37–54 β-hairpin core. Distances identify potential hydrogen-bonding contacts.

| **Miniprotein** | **Backbone N–O contacts (≤3.5 Å)** | **Distance range (Å)** | **αSyn residues contacted** |
|---|---|---|---|
| **BB-6** | **10** | 2.75–3.22 | Y39, G41, K43, V52, T54, A56 |
| **HS-31** | 7 | 2.71–3.38 | Y39, G41, K43, H50, V52 |
| **LB-95** | 6 | 2.65–3.32 | Y39, G41, H50, V52 |
| **PD-52** | 7 | 2.70–3.25 | Y39, G41, K43, V52 |

